# Sequential sensitizer screens uncover a RAP1-MAPK signaling crosstalk that limits responses to KRAS inhibition

**DOI:** 10.64898/2026.11.30.770106

**Authors:** Bettina Sajtos, Jonas Bayerl, Beate Kratschmann, Florian Andersch, Robert Kalis, Johanna Reiner, Vivien Vogt, Jakob Grünewald, Sofia Moysiadou, Katarzyna Speichert, Melanie de Almeida, Michaela Fellner, Anna C. Obenauf, Johannes Zuber

## Abstract

KRAS inhibitors (KRASi) have emerged as promising cancer therapeutics but show limited efficacy as monotherapies. To systematically map genetic sensitizers to KRASi, we devised a sequential CRISPR/Cas9-based screening approach combining genome-wide drug modifier screens in treatment-naïve and -adapted cell culture models followed by focused screens in vivo. While diverse models displayed highly context-specific gene-drug interactions, sensitizing hits in several focal adhesion signaling components, particularly RAPGEF1, were conserved across multiple cancer lines in vitro and in vivo. Mechanistically, we find that cancer cells hijack a developmental crosstalk between RAPGEF1-RAP1 and MAPK signaling to override the effects of KRASi. Suppression of this compensatory mechanism strongly enhances the antiproliferative and proapoptotic effects of KRASi, resulting in deeper and more sustained tumor control. These findings highlight the plasticity in RAS signaling pathways as a central resistance mechanism and identify RAPGEF1 as a potential target to boost the efficacy of KRASi.

## Introduction

KRAS is among the most frequently mutated oncogenes, with high prevalence in pancreatic, lung, and colorectal cancers^1^. After decades of research, KRAS has become druggable, with covalent inhibitors of KRAS^G12C^, like sotorasib and adagrasib^2,3^, being the first to receive FDA approval. In parallel, there has been a surge in the development of compounds with different modes of action targeting other KRAS alleles^4–7^. Despite clear clinical benefits, responses to single-agent KRAS inhibition remain heterogeneous and mostly transient^8–11^, due to the emergence of resistance states through a variety of mechanisms^12^.

Genetic resistance can arise through primary KRAS mutations in the inhibitor binding pocket^8,13,14^ or secondary mutations or copy number variations in other RAS/MAPK signaling pathway components^13,15,16^ with most of these alterations converging on the reactivation of the MAPK signaling pathway. In addition, the absence of such genetic alterations in a large fraction of patients^7^ suggests that non-genetic mechanisms of drug adaptation represent a major cause of resistance to KRASi^16–24^. At present, the molecular underpinnings of these processes remain poorly understood, yet defining them will be crucial for the development of mechanistically informed combination therapies.

Proliferation-based CRISPR screens have emerged as a transformative approach to systematically identify genetic drivers and dependencies in cancer^25^. Combined with drug treatments, they enable the identification of genes determining drug sensitivity and resistance^26–29^. Such drug modifier screens have been performed in various KRAS-driven cancer cell lines, which revealed selective dependencies on MAPK and Hippo signaling members under KRASi treatment^15,30–32^. However, many key oncogenic functions of KRAS, e.g. in metabolism, invasion, angiogenesis, metastasis, and immune evasion, cannot be modeled in standard cell culture, which also fails to recapitulate the metabolic and cytokine milieu in tumors. In-vivo drug modifier screens could offer a more patho-physiologically relevant approach to characterize KRAS-associated co-dependencies and combinatorial therapeutic concepts. However, such screens remain technically challenging due to limited library sizes that can be represented in vivo and maintained under drug treatment.

In this study, we established orthotopic mouse models of KRAS^G12C^ driven pancreatic and lung adenocarcinoma that enable high-throughput genetics in vivo and recapitulate transient and incomplete responses to KRASi observed in human patients. Using a sequential screening approach combining genome-scale in-vitro and focused in-vivo screens, we define the landscape of sotorasib-induced dependencies. Our work nominates candidates for rational KRASi combination therapies and lays out an experimental framework for discovering combinatorial concepts for cancer therapeutics.

## Results

### Genome-wide CRISPR screens uncover context-specific and shared modifiers of KRAS inhibition

To establish syngeneic KRAS^G12C^-driven models for sequential in-vitro / in-vivo screens, we converted endogenous KRAS^G12D^ mutations in two genetically engineered mouse models of lung (KP3) and pancreatic (EPP2) adenocarcinoma^33^ to KRAS^G12C^ using CRISPR-mediated homology-directed repair (**Extended Data Fig. 1a-c**). As expected, this allele exchange rendered the derived cell lines (termed EPP2C and KP3C, respectively) sensitive to sotorasib treatment (**Extended Data Fig. 1d**). To systematically identify candidate modifiers of KRASi, we performed genome-wide CRISPR screens in both murine models as well as in human KRAS^G12C^-driven lung (NCIH358) and pancreatic (MIAPaCa-2) adenocarcinoma cell lines with and without sotorasib treatment (**Fig. 1a**). All models were engineered to harbor tightly doxycycline-inducible Cas9 (iCas9) alleles^34^, providing full time-control over gene editing. To maintain full library representation and facilitate the detection of negatively selected sgRNAs that sensitize to KRASi, we carefully selected drug doses that only partially inhibited proliferation in long-term treatment assays (**Extended Data Fig. 1e** and Supplementary Table 1).

**Figure 1.**
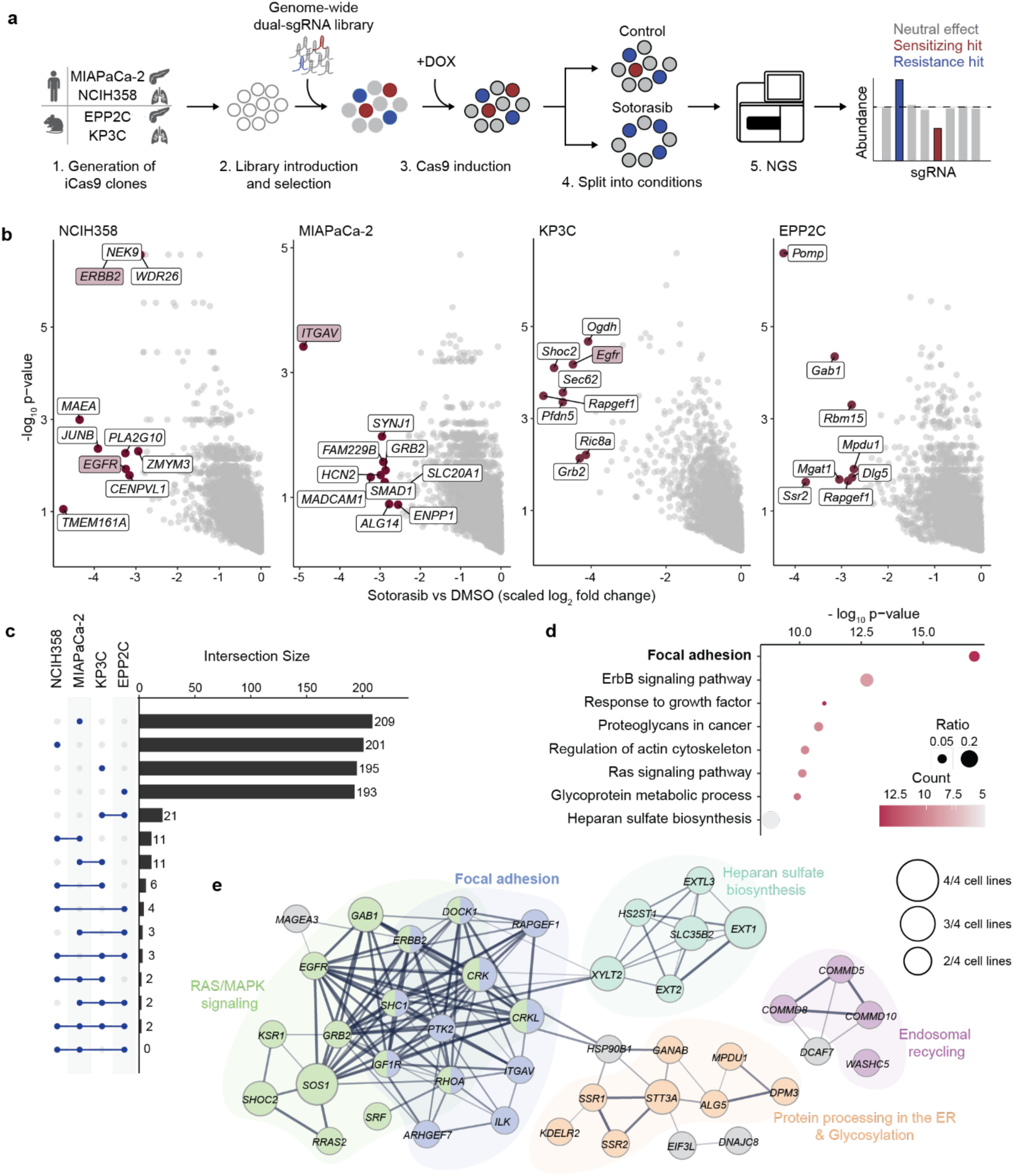
Genome-wide drug sensitizer screens in KRAS^G12C^-driven cell lines identify context-specific and conserved modifiers of sotorasib responses in vitro. **a**, Schematic of the screening workflow (created with BioRender icons). **b**, Gene level depletion of guides in sotorasib (NCIH358: 3 nM, MIAPaCa-2 4 nM, KP3C 125 nM, EPP2C: 400 nM) vs DMSO-treated CRISPR screen in human and murine cancer lines. Selected top sensitizers are labeled and RTKs are highlighted. **c**, UpSet plot showing overlap of top-ranked sensitizing hits across all cell lines. **d**, GO term enrichment analysis of sensitizer genes scoring in ≥2 cell lines. **e**, Functional interaction network of overlapping sensitizer hits. Nodes are colored by their GO term category; edges represent STRING interaction scores.

**Extended Data Figure 1.**
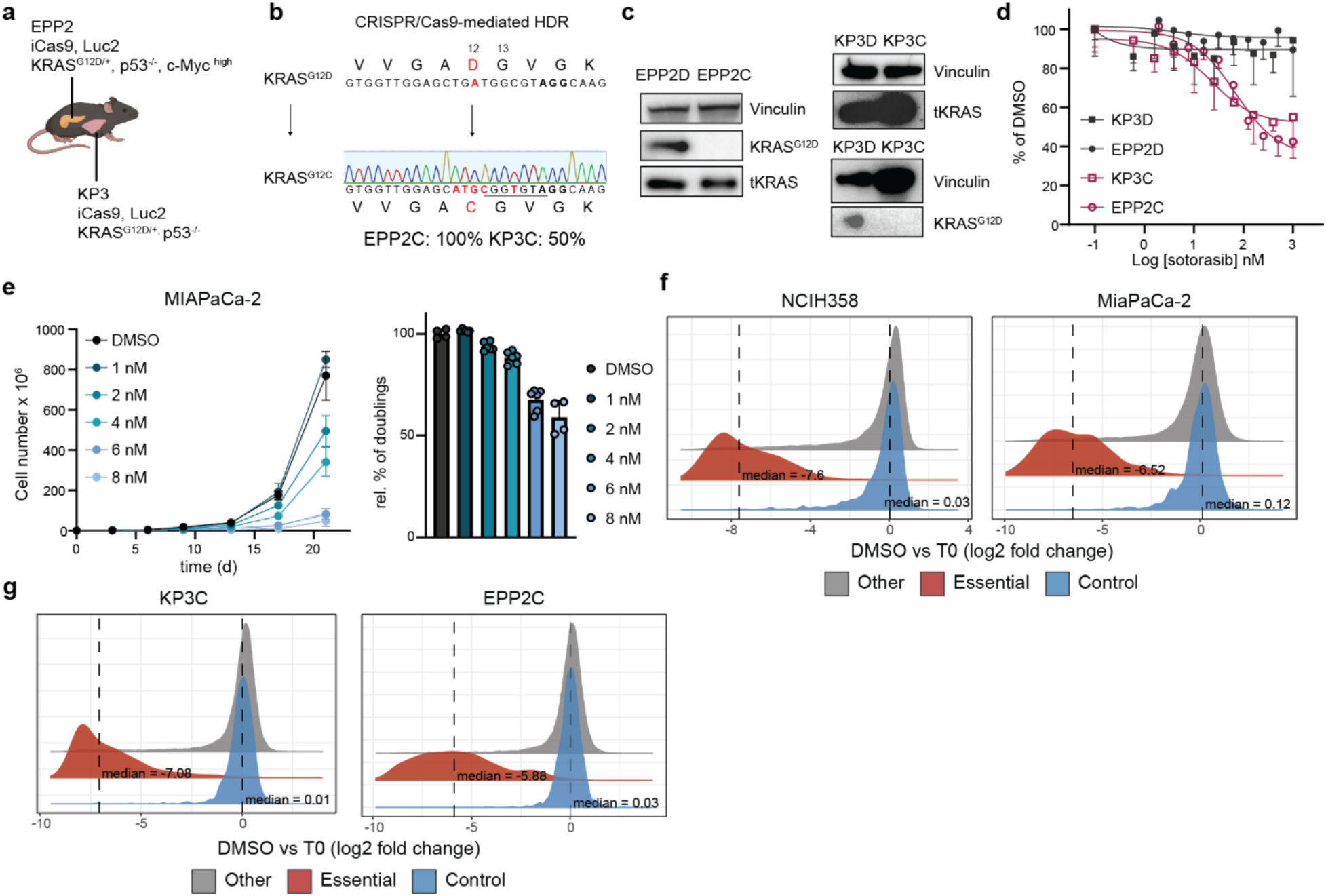
In vitro genome-wide CRISPR screens identify context-specific and conserved modifiers of sotorasib response. **a-c**, Generation and characterization of KRAS^G12C^-driven murine cancer models via CRISPR/Cas9-mediated HDR. (a, Created with BioRender.) **d,** Sotorasib dose-response curves in parental and G12C cell lines. **e,** Long-term sotorasib treatment in MIAPaCa-2 as a representative example for screen-dose finding, n=6. **f-g,** Screening quality represented as the separation of essentials from non-essentials across cell lines in the dropout (DMSO) conditions. Vertical lines indicate median lfc of essentialome and control genes.

Genome-wide CRISPR screens in vitro in all four cell lines showed a high technical quality and dynamic range, as determined by a strong dropout of sgRNAs targeting core essential genes (average log_2_FC <-6; **Extended Data Fig. 1f, g**). Comparisons between sotorasib- and DMSO-treated cells revealed strongly sensitizing genetic interactions in all four models that showed a remarkable degree of diversity between different models (**Fig. 1b,c**). In fact, only two genes, *SOS1* and *EXT1*, were identified consistently as sensitizers across all four models. SOS1, a KRAS guanine nucleotide exchange factor, has been implicated previously as a synergistic partner with KRAS inhibition^35^, while EXT1 is a key enzyme in the biosynthesis of heparan sulfate proteoglycans, which are known to modulate growth factor signaling^36^. Notably, distinct receptor tyrosine kinases (RTKs) emerged as cell line-specific dependencies, such as *ERBB2* and *EGFR* in NCIH358 and *ITGAV* in MIAPaCa-2 (**Fig. 1b**), indicating that RTK-mediated adaptation mechanisms can be highly context-specific.

To define conserved pathways modulating KRASi responses, we focused further analyses on sensitizer hits that were detected in at least two cell lines (**Fig. 1c**). GO-term analyses revealed significant enrichments of genes associated with focal adhesion, RTK/RAS signaling, actin cytoskeleton regulation, and heparan sulfate biosynthesis (**Fig. 1d**). We further used the identified components of enriched pathways to construct a STRING interaction network (**Fig. 1e**), which revealed numerous interactions between RAS/MAPK signaling (*SHOC2*, *RRAS2*, *SOS1*, *KSR1*, *EGFR*, *ERBB2*, *IGF1R*, *GAB1*, *SHC1*, *SRF*) and the focal adhesion pathway (*RHOA*, *CRK*, *CRKL*, *ITGAV*, *ILK*, *RAPGEF1*), suggesting that these two pathways are functionally linked under KRASi treatment. Additional modules such as heparan sulfate biosynthesis^37^, glycosylation^38,39^, and endosomal recycling are all known to modulate the surface abundance and/or activity of RTKs, highlighting the relevance of alternative growth stimuli upon suppression of oncogenic KRAS.

### KRAS^G12C^-driven orthotopic transplantation models recapitulate transient responses to sotorasib in human patients

As key oncogenic functions of KRAS as well as possible adaptation mechanisms to KRASi are mediated and shaped by the tumor microenvironment, findings obtained in cultured cancer cell lines need to be validated in disease-relevant models in vivo. To establish suitable models for probing sensitizer interactions in vivo, we transplanted iCas9-engineered EPP2C and KP3C cells orthotopically into the pancreas and the lung, respectively, and determined their responsiveness to sotorasib treatment upon tumor formation. In both models, tumors initially responded to sotorasib, but rapidly relapsed and progressed under drug treatment with very little mouse-to-mouse variation, suggesting that drug-tolerant states emerge through a stereotypic adaptive process (**Fig. 2a,b**). To assess the stability of these states, we isolated cells from relapsed tumors, expanded them under continued drug treatment in short-term culture, and re-transplanted them into mice. While serially transplanted control tumors responded like in primary recipients, tumors derived from relapses retained their drug-tolerant state (**Fig. 2c**). This state was also maintained over extended periods of in vitro culture, where cells derived from relapsed tumors reactivated MAPK signaling and proliferated under high sotorasib concentrations (**Fig. 2d-f**). Whole-exome sequencing did not reveal any established resistance-conferring mutations or genomic aberrations, further indicating that drug-tolerance arises through a non-genetic adaptation mechanism.

**Figure 2.**
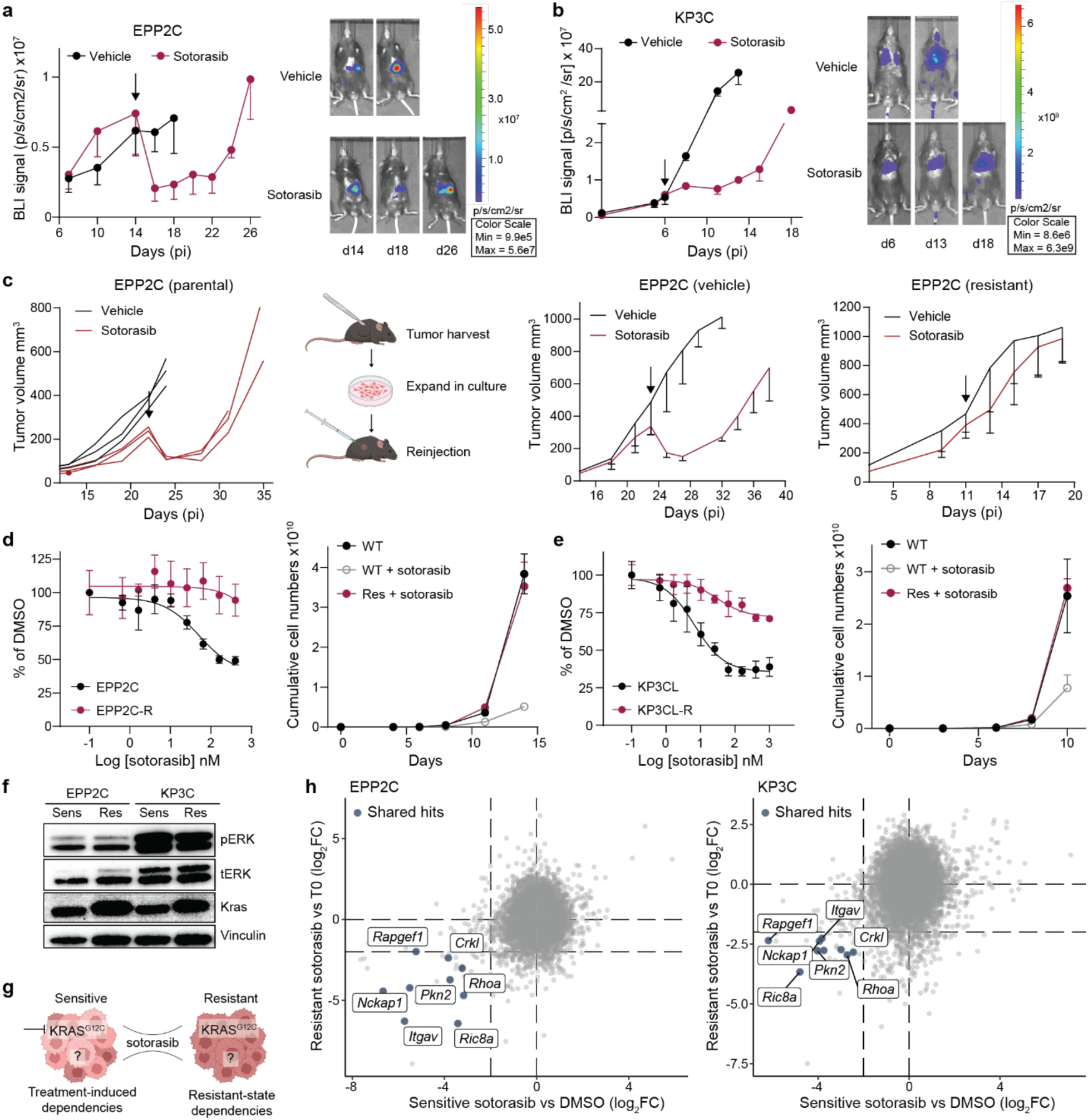
In vitro screens in sotorasib-adapted resistant models identify state-specific dependencies. **a-b**, Representative orthotopic tumor growth and response to sotorasib (100 mg/kg q.d.) treatment in murine pancreatic and lung adenocarcinoma models; n=3-6 per condition. Drug treatment was initiated at marked time point. **c,** Vehicle or sotorasib-treated tumors were harvested and after a short expansion of the cells in culture with 500 nM sotorasib, they were reinjected (1 mio/mouse) to rechallenge with treatment (sotorasib 100 mg/kg q.d., n=3-4 per condition). Scheme created with BioRender. **d-e,** In vitro testing of resistant states in EPP2C or KP3C cells with dose-response assays and growth curves (500 nM sotorasib); n=3. **f,** Immunoblotting of pERK in sensitive vs resistant cells shows that resistant cells reactivate signaling under drug treatment (400 nM sotorasib) to levels similar to those observed in untreated sensitive cells. **g-h,** Overlap of genome-wide CRISPR screens in treatment-naïve and -resistant models of EPP2C and KP3C, respectively. Highlighted hits in blue represent genes related to focal adhesion signaling and actin cytoskeleton remodeling.

**Extended Data Figure 2.**
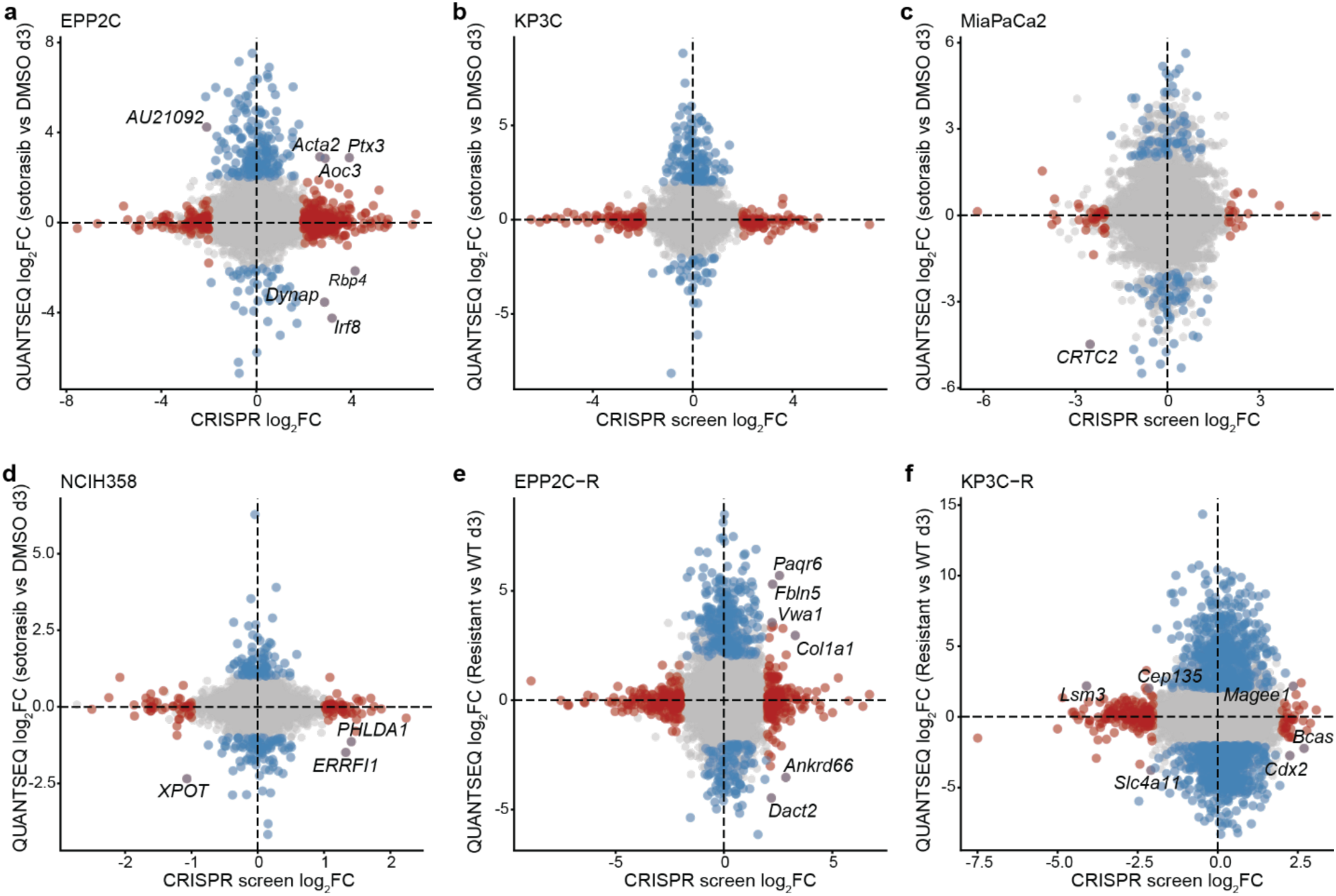
Deregulated genes are poor predictors of KRASi dependencies. **a-d**, Comparisons of CRISPR screening results with transcriptome profiling upon acute KRASi inhibition (day 3) in four KRAS^G12C^-driven cell lines show minimal overlap between differentially expressed genes (two-fold deregulated with p-value<0.05; in blue) and CRISPR screen hits (two-fold enriched/depleted with p-value<0.05; in red) that functionally alter KRASi responses upon knockout. Few genes significantly scoring in both analyses transcriptomic and screening datasets of the respective cell line are labeled (in purple). Sotorasib concentrations used for screens: EPP2C 400 nM, KP3C 120 nM, MIAPaCa-2 4 nM and NCIH358 3 nM. Sotorasib concentrations used for gene expression analysis: EPP2C 400 nM, KP3C 125 nM, MIAPaCa-2 10 nM, NCIH358 10 nM for 3 days. **e-f**, Comparisons of CRISPR screening results and transcriptome profiling in two drug-resistant lines isolated from relapsed tumors show minimal overlap between CRISPR screen hits (two-fold enriched/depleted with p-value<0.05; in red) and genes that are differentially expressed in drug-resistant vs. drug-naïve states (two-fold deregulated with p-value<0.05; in blue). Few genes significantly scoring in both analyses are labelled (in purple). Transcriptomic and screening datasets of the respective cell line are marked and labeled. Resistant cells were cultured continuously at 400-500 nM sotorasib. All screening datasets have been filtered for baseline essentials (DMSO vs T0 2.5-fold depleted).

### Treatment-adapted resistant models depend on focal adhesion pathways

To explore genes and pathways involved in this adaptation mechanism, we performed 3’end mRNA sequencing after three days of sotorasib treatment in our screening models and compared results to our functional-genetic analyses. While sotorasib triggered complex transcriptional changes in all four models, transcriptionally altered genes showed minimal to no overlap with hits in our CRISPR screens (**Extended Data Fig. 2a-d**), indicating that most functionally relevant drug modifiers are not transcriptionally deregulated.

As an alternative approach, we sought to functionally identify sotorasib-induced dependencies that are preserved in sotorasib-tolerant states. To this end, we performed genome-wide in-vitro CRISPR screens in lung and pancreatic cancer cells isolated from relapsed tumors under sotorasib treatment and compared them to drug-modifier screens in treatment-naïve counterparts (**Fig. 2g,h**). These comparisons revealed sotorasib sensitizers that were conserved in the in-vivo generated drug-tolerant state, as well as several additional dependencies that emerged specifically in the drug-resistant state. Notably, the majority of identified drug modifier genes were not transcriptionally altered in sotorasib resistant cells, and none of the strongly deregulated genes turned out to have a functional impact on drug sensitivity (**Extended Data Fig. 2e,f**). Overall, we identified nine hits that strongly sensitized our lung and our pancreatic cancer model to sotorasib and were preserved as dependencies in drug-tolerant states in both models (**Fig. 2h**). Remarkably, seven of these genes were components of focal adhesion and/or actin cytoskeleton remodeling pathways (*Rapgef1*, *Crkl*, *Itgav*, *Nckap1*, *Pkn2*, *Rhoa*, *Ric8a*), underscoring the importance of adhesion-mediated survival programs in both treatment-naïve and drug-adapted states.

### Focused CRISPR screens identify modifiers of sotorasib sensitivity in vivo

To further investigate sotorasib-induced dependencies detected in genome-wide sensitizer screens across multiple in-vitro models in a more disease-relevant context, we sought to perform candidate-focused sensitizer screens in orthotopic EPP2C and KP3C tumors in vivo. Barcoding experiments showed that we can detect approximately 10,000 sgRNAs in each recipient mouse in both models, while sotorasib treatment reduced this number to approximately 3,000 sgRNAs (**Extended Data Fig. 3a**). Based on these pilot studies, we limited the complexity of our focused libraries to <1,000 genes (2 dsgRNA constructs per gene). The libraries comprised the top in vitro hits from each cell line, genes differentially expressed following sotorasib treatment, manually selected candidates with expected in vivo-specific functions, such as autophagy-related genes^40^, and neutral and essential control genes (**Extended Data Fig. 3b,c**). Upon orthotopic transplantation and engraftment of library-transduced EPP2C or KP3C cells, recipient mice were assigned to treatment and non-treatment cohorts balanced for tumor size, sex, and age. When mice reached an experimental endpoint, genomic DNA was isolated from orthotopic tumors and the library representation was determined through next-generation sequencing (NGS) of PCR-amplified sgRNA cassettes (**Fig. 3a**). Neutral control sgRNAs were well-retained and control sgRNAs targeting essential genes were depleted in most recipient mice (**Extended Data Fig. 3d,f**), while replicates showing a random dropout of neutral controls were excluded from downstream analyses. To establish a statistical read-out for in-vivo drop-out screens, we compared the effects of each individual sgRNAs across all mice to a reference distribution of all neutral control sgRNAs across all mice. Using this statistical framework, core essential genes and other known dependencies such as *Kras* were readily detectable, with effect sizes and statistical significance comparable to those observed in in-vitro screens (**Extended Data Fig. 3e,g**).

**Figure 3.**
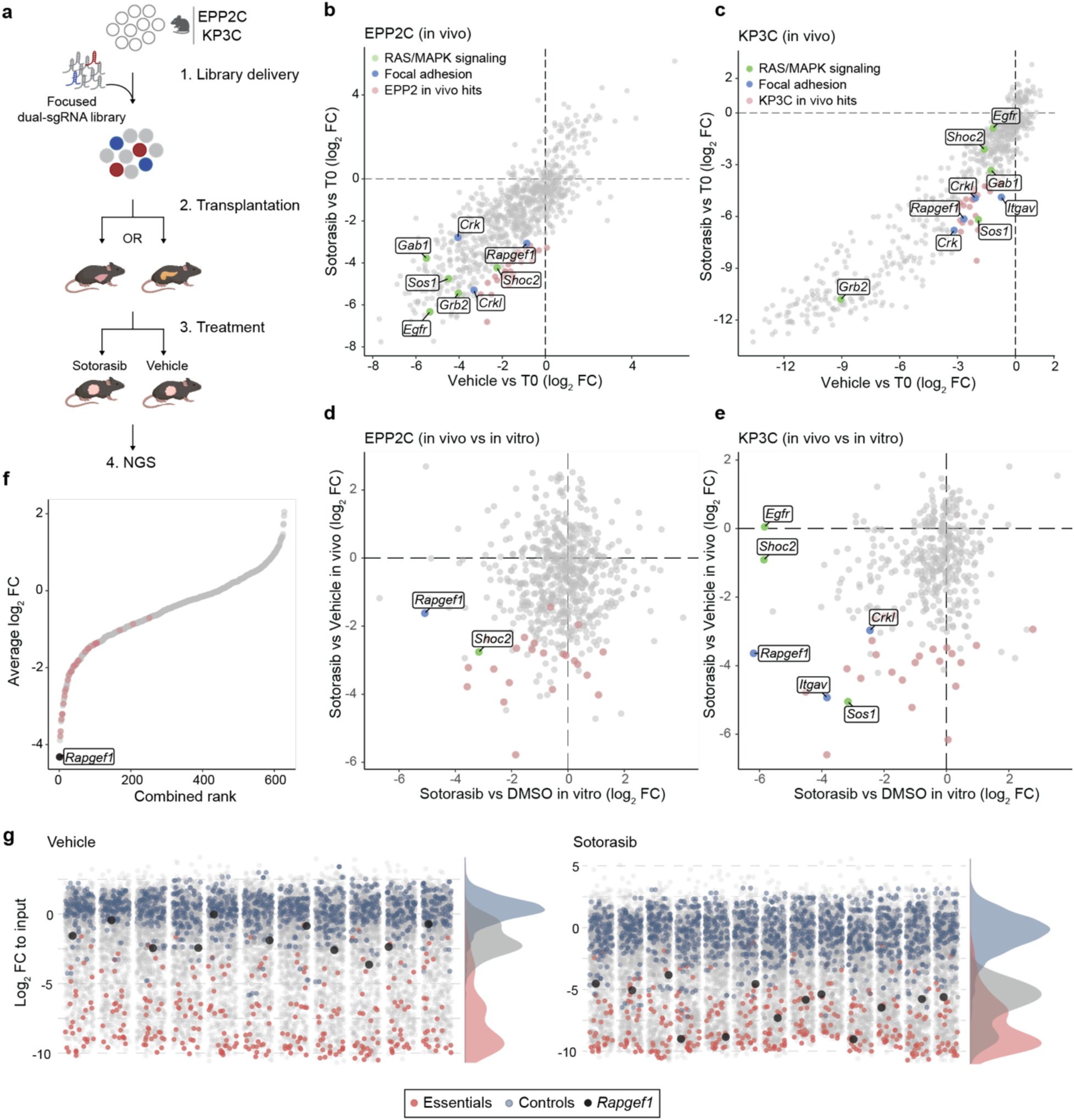
Focused in vivo screens identify modifiers of KRAS inhibition under physiological conditions. **a**, In vivo screening workflow. Created with BioRender. **b-c,** Average gene-level log_2_FC in vehicle versus sotorasib conditions in KP3C and EPP2C in vivo screens. **d-e,** Gene level comparison between EPP2C and KP3C in-vitro and in-vivo screens after removing genes that strongly deplete in vehicle treated mice. **f,** Rank plot of average log_2_FC across in-vitro and in-vivo screen in murine models (b-e). **g,** Jitter plots visualizing guide-level log2 fold change (relative to injected library) for vehicle- and sotorasib-treated cohorts in the KP3C in vivo screen, with the best-ranked *Rapgef1*-targeting guide highlighted; n=11-13 per condition.

**Extended Data Figure 3.**
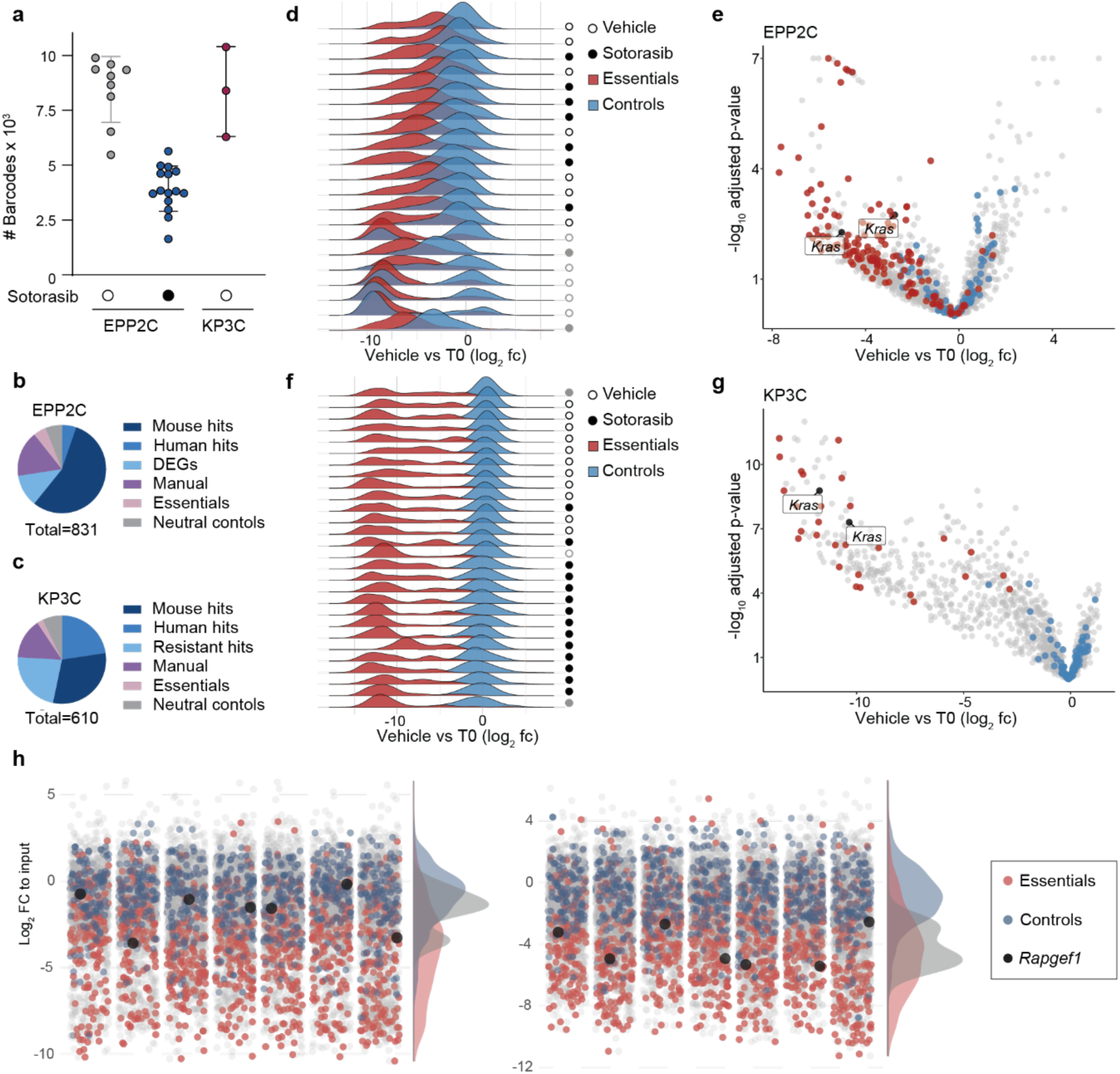
Focused in vivo screens identify modifiers of KRAS inhibition. **a**, Number of identified barcodes in the EPP2C and KP3C models with or without sotorasib treatment. **b-c,** Composition of focused dual-sgRNA libraries screened in EPP2 and KP3C models. **d-f**, Guide distribution across replicate mice (n=9-16 /cohort before filtering) from the EPP2C (d) and KP3C (f) screen. Mice that did not pass quality filtering are marked with grey circles. **e-g**, Volcano plot of the average guide-level log2 fold change in the Vehicle vs. T0 condition from the EPP2C (d) and KP3C (f) screen on guide-level. **h**, Jitter plots visualizing guide-level log2 fold change (relative to injected library) for vehicle- and sotorasib-treated cohorts in the EPP2C in vivo screen, with the best-ranked *Rapgef1*-targeting guide highlighted; n=7 per condition.

Comparisons between in-vitro and in-vivo screens in drug-naïve cells revealed marked differences, particularly among dependencies on RAS/MAPK signaling regulators. For instance, *Grb2*, a top-scoring sotorasib-specific dependency in KP3C cells in vitro (**Fig. 1b**), became generally essential in both in-vivo models (**Fig. 3b,c**). Similarly, loss of *Egfr* was deleterious in both untreated and treated EPP2C tumors in vivo, while KP3C tumors did not show a dependency on *Egfr* or *Shoc2* in either condition, even though both genes were top-scoring hits that sensitized KP3C cells to sotorasib in vitro (**Fig. 3d,e**). Thus, gene-drug interactions in RAS/MAPK signaling not only vary between different models, but also between in-vitro and in-vivo conditions. In contrast, members of the focal adhesion signaling pathway validated as dependencies in both models in vivo, and when we integrated results of our in-vitro and in-vivo screens, *Rapgef1* emerged as the most consistent sensitizer to KRAS inhibition (**Fig.3f-g** and **Extended Data Fig. 3h**).

### Suppression of RAPGEF1 potentiates antiproliferative and proapoptotic effects of sotorasib in treatment-naïve and -resistant models

Our sequential in-vitro and in-vivo screens in treatment-naïve and resistant models recurrently identified RAPGEF1 as a top hit conferring sensitivity to sotorasib treatment. In competitive proliferation assays in murine KRAS^G12C^-driven cancers, *Rapgef1*-KO cells were rapidly eliminated by sotorasib treatment in three independent models, while only mild or no such effects were observed in the absence of drug (**Fig. 4a** and **Extended Data Fig. 4a,b**). Dose-response assays and crystal violet staining further corroborated enhanced drug sensitivity of *Rapgef1*-KO cells (**Fig. 4b,c**).

**Figure 4.**
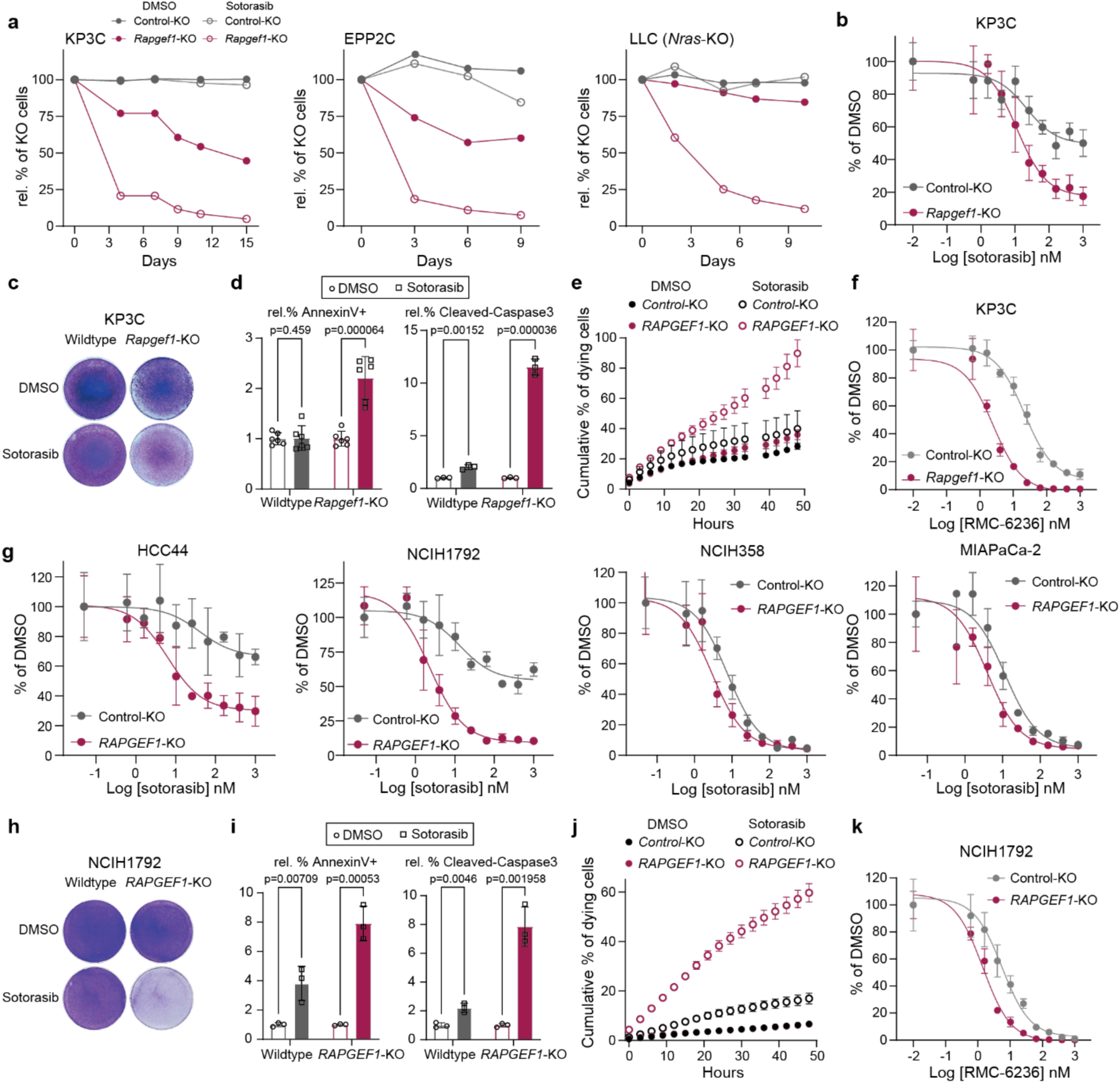
RAPGEF1 loss potentiates antiproliferative and proapoptotic effects of sotorasib in pancreatic and lung cancer models. **a**, Competitive growth assays in *Rapgef1*-KO and Control-KO murine cancer cells ± sotorasib (100 nM KP3C, 60 nM EPP2C, 20 nM LLC). **b,** Sotorasib dose-response in KP3C cells assessed by flow cytometry (mean ± s.d., n=3). **c,** Crystal violet staining of KP3C cells ± 200 nM sotorasib. **d,** Staining for cell death markers in KP3C cells after 160 nM sotorasib treatment, n=6. **e,** Incucyte quantification of cell death using Cytotox Green dye in KP3C cells ± 160 nM sotorasib (mean ± s.d., n=3). **f,** RMC-6236 dose-response in KP3C cells assessed by flow cytometry (mean ± s.d., n=3). **g,** Sotorasib dose-response in NCIH1792 cells (mean ± s.d., n=3). **h,** Crystal violet staining of NCIH1792 cells ± 200 nM sotorasib. **i,** Cell death marker staining in NCIH1792 cells ± 80 nM sotorasib, n=3. **j,** Incucyte quantification of cell death using Cytotox NIR dye in NCIH1792 cells ± 80 nM sotorasib (mean ± s.d., n=3). **k,** RMC-6236 dose–response in NCIH1792 cells (mean ± s.d., n=3).

**Extended Data Figure 4.**
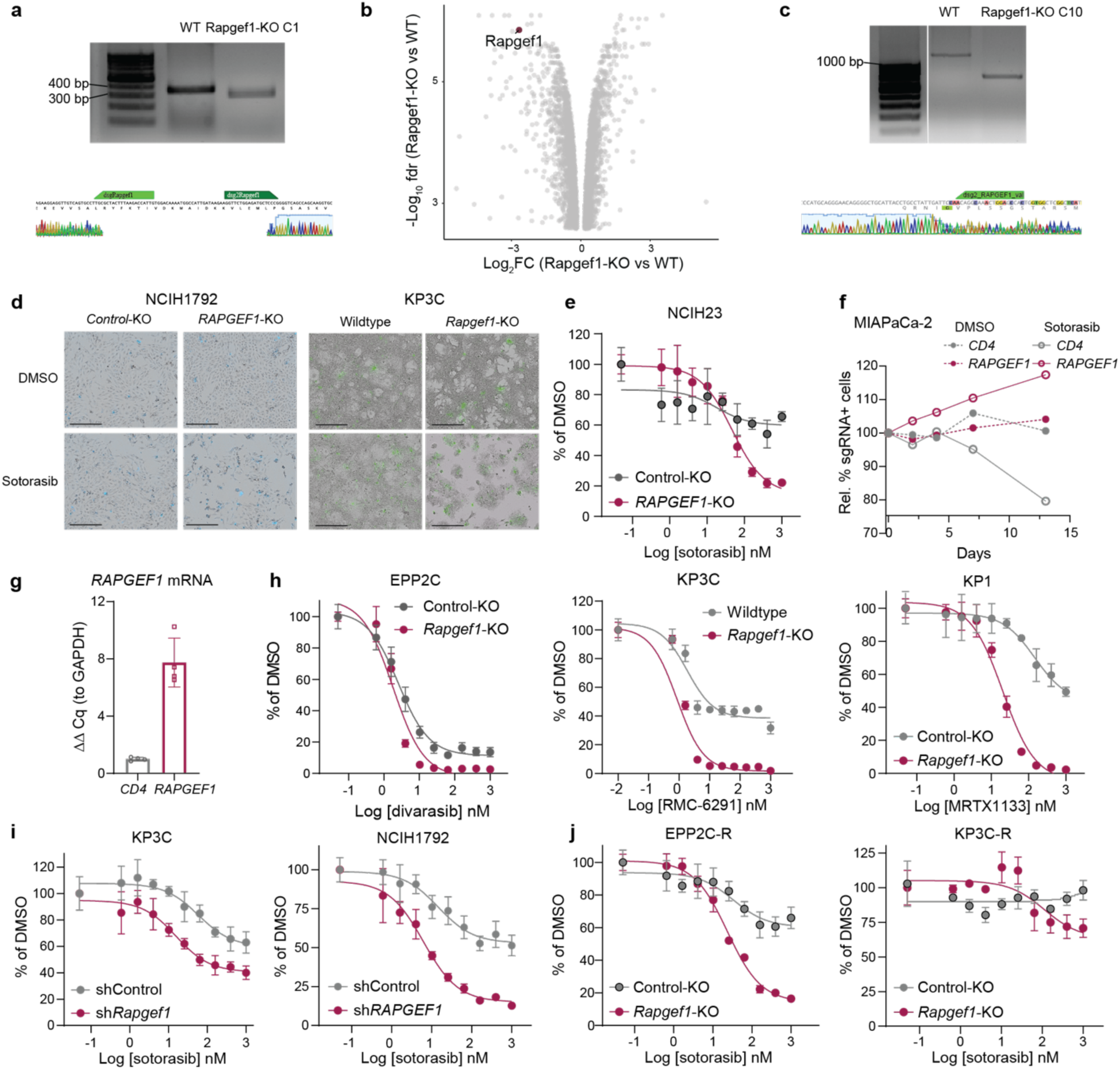
RAPGEF1 loss potentiates antiproliferative and proapoptotic effects of sotorasib in pancreatic and lung cancer models. **a-b**, *Rapgef1*-knockout validation in KP3C cells on the DNA and protein levels. The PCR amplicon was submitted to Sanger sequencing. **c,** *RAPGEF1*-knockout validation in NCIH1792 cells on the DNA level. The PCR amplicon was submitted to Sanger sequencing. **d,** Representative images of KP3C and NCIH1792 cells from the Incucyte cell death assay related to Figure 4e,j. Scale bars: 400 μm. **e,** Sotorasib dose-response in NCIH23 cells (mean ± s.d., n=3). **f,** Competitive growth assay with CRISPRa engineered MIAPaCa-2 cells ± 10 nM sotorasib. **g,** qPCR validation of CRISPRa-mediated overexpression of RAPGEF1, n=4. **h,** Competitive growth assay in KRAS mutated cell lines using alternative RAS inhibitors (mean ± s.d., n=3). **i,** Sotorasib dose-response assays in Control- vs *RAPGEF1*-KD KP3C or NCIH1792 cells, (mean ± s.d., n=3). **j,** Sotorasib dose-response assays in Control- vs Rapgef1-KO sotorasib-adapted resistant cells, (mean ± s.d., n=3).

First-generation KRAS^G12C^ inhibitors predominantly induce cytostatic effects with minimal induction of apoptosis^41^, which may contribute to their limited clinical efficacy. Indeed, limited pro-apoptotic effects of sotorasib were seen using Annexin V and cleaved caspase-3 staining, as well as live-cell imaging, in wildtype cells. By contrast, in *Rapgef1*-KO cells, KRASi resulted in a marked increase of apoptotic cell fractions (**Fig. 4d,e** and **Extended Data Fig. 4d**), indicating that loss of RAPGEF1 sensitizes to KRASi by promoting apoptosis.

While loss of Rapgef1 strongly increased the sotorasib sensitivity in all three analyzed mouse models, the scale of these effects was more variable in human KRAS^G12C^-driven cancer cell lines. In HCC44, NCIH1792 and NCIH23 lung adenocarcinoma cells, which are moderately sensitive to sotorasib at baseline, loss of RAPGEF1 strongly increased their sensitivity (**Fig. 4g-h** and **Extended Data Fig. 4e**). By contrast, NCIH358 and MIAPaCa-2 cells, which are commonly used as highly sotorasib-sensitive models, only showed slight sensitivity gains upon RAPGEF1 depletion. Interestingly, CRISPRa-induced overexpression of RAPGEF1 reduced the sotorasib sensitivity of MIAPaCa-2 cells (**Extended Data Fig. 4f,g**), suggesting that RAPGEF1/RAP1 signaling can drive resistance in this model upon activation. In NCIH1792 lung adenocarcinoma cells, loss of RAPGEF1 again strongly enhanced pro-apoptotic effects of sotorasib (**Fig. 4i,j** and **Extended Data Fig. 4d**). Sensitizing effects of *RAPGEF1* suppression were further confirmed using RNAi as an orthogonal tool (**Extended Data Fig. 4i**). Moreover, in sotorasib resistant murine models, *Rapgef1* knockout restored sotorasib sensitivity to levels comparable to sensitive controls, in line with our screening data (**Extended Data Fig. 4j**).

We further evaluated whether loss of *RAPGEF1* confers vulnerability to other RAS pathway inhibitors. *RAPGEF1* knockout cells displayed increased sensitivity to divarasib (KRAS^G12C^ off-state inhibitor), RMC-6291 (KRAS^G12C^ on-state inhibitor), RMC-6236 (pan-RAS inhibitor), and MRTX1133 (KRAS^G12D^ inhibitor) (**Fig. 4f,k** and **Extended Data Fig. 4h**), demonstrating that loss of *RAPGEF1* broadly sensitizes to different classes of RAS inhibitors. Collectively, these findings suggest that RAPGEF1 suppression can not only boost initial responses to sotorasib but also resensitize drug-tolerant states.

### RAPGEF1 mediates MAPK signaling rebound following KRASi

Having identified and validated that RAPGEF1 suppression sensitizes to KRASi across multiple cancer models, we sought to explore whether and how RAPGEF1 influences MAPK pathway suppression following KRASi. Sotorasib treatment of wildtype KP3C cells led to a moderate and transient suppression of phospho-ERK levels (**Fig. 5a**), as has been described in other KRAS^G12C^-driven cell lines^18,42^. Consequently, transcription of *Dusp6*, a well-established direct transcriptional target of ERK/MAPK signaling^43^, was transiently downregulated and rapidly restored (**Fig. 5b**). By contrast, in the absence of RAPGEF1, sotorasib led to profound and durable suppression of phospho-ERK and *Dusp6* transcription, as well as induction of apoptosis as determined by detection of cleaved Caspase 3 (**Fig. 5a**). These effects were confirmed in mRNA sequencing analyses at different time points: Although initial responses to sotorasib treatment were highly similar in wildtype and *Rapgef1*-KO cells, most transcriptional targets were restored in RAPGEF1-proficient cells within 48 hours of drug treatment. This rebound was not observed in the absence of RAPGEF1 (**Fig. 5c,d**). Together, these findings suggest that RAPGEF1 is mediating a compensatory mechanism that rapidly restores MAPK signaling activity upon KRASi treatment.

**Figure 5.**
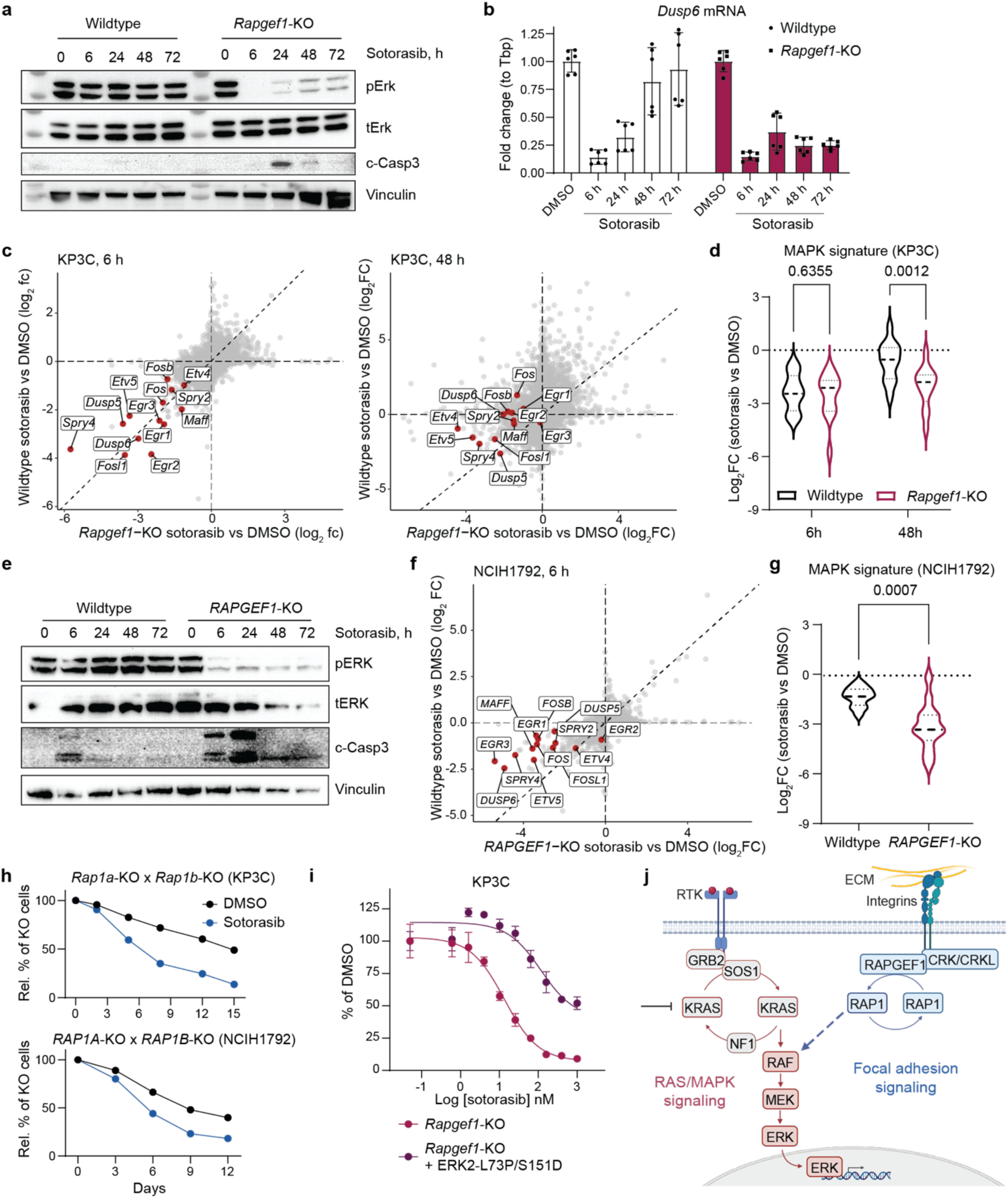
RAPGEF1 loss leads to a more sustained suppression of the KRAS-MAPK signaling pathway. **a**, Immunoblot after sotorasib (100 nM) time course treatment in KP3C cells. **b,** Fold change of Dusp6 expression after sotorasib (200 nM) time course treatment in KP3C cells measured via qPCR, n=6. **c,** Differential gene expression analysis in KP3C cells determined from RNAseq (200 nM sotorasib). **d,** MAPK signature changes quantified from (c). Statistical comparison via Wilcoxon matched-pairs signed rank test. **e,** Immunoblot after sotorasib (200 nM) time course treatment in NCIH1792 cells. **f,** Differential gene expression analysis in NCIH1792 cells determined from RNAseq (200 nM sotorasib). **g,** MAPK signature changes quantified from (f). Statistical comparison via Wilcoxon matched-pairs signed rank test.**h,** Competitive growth assay in RAP1A and RAP1B dual-KO cells ± 80 nM sotorasib. **i,** Sotorasib dose-response assay with or without active ERK2^MUT^ expression and Rapgef1-KO in KP3C cells, (mean ± s.d., n=3). **j,** Working model depicting the crosstalk between the focal adhesion and MAPK signaling pathways via Rap1 (created with BioRender).

**Extended Data Figure 5.**
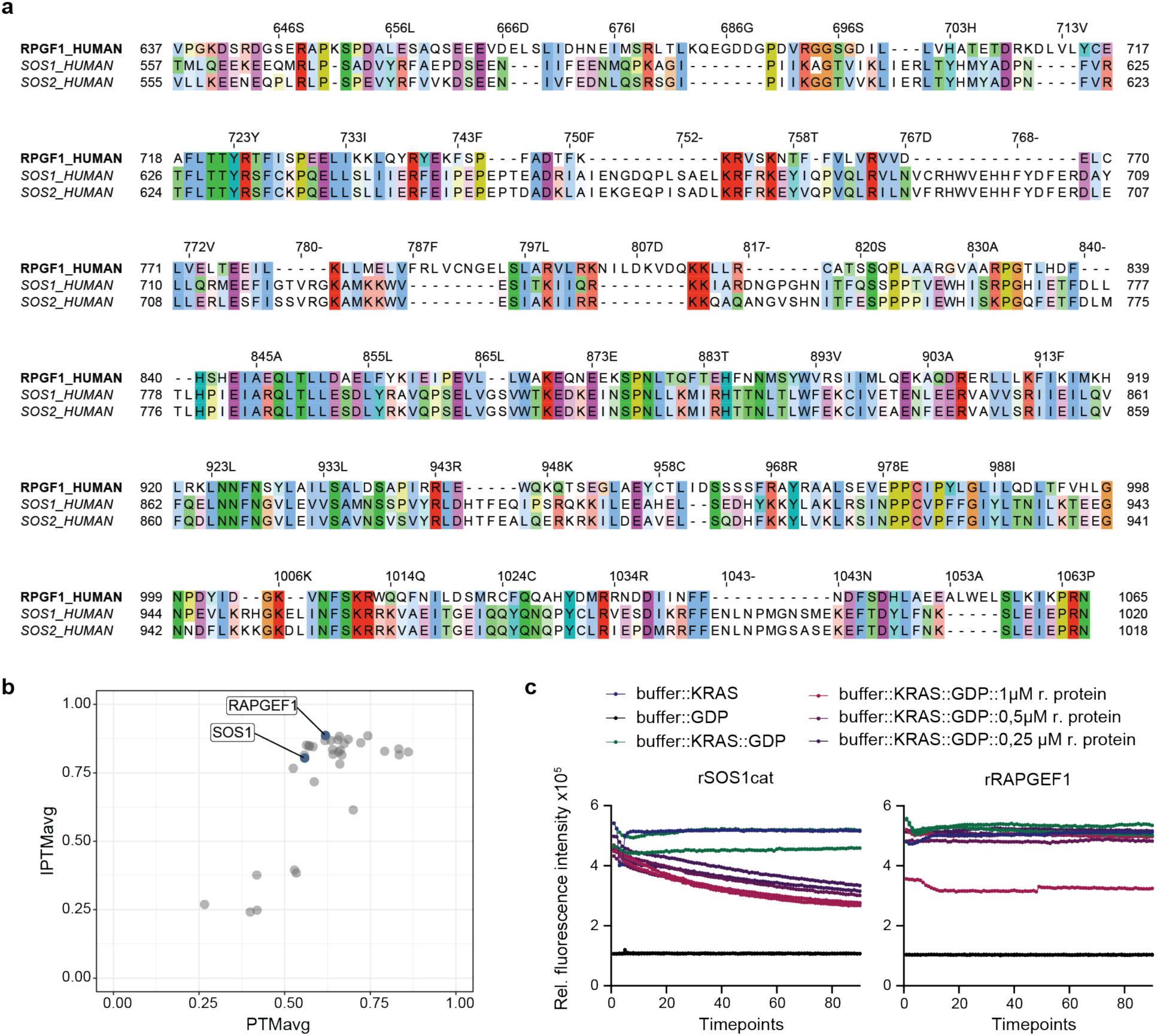
Investigating the direct interaction between KRAS and RAPGEF1. **a**, Alignment of the catalytic RAS GEF domains of RAPGEF1, SOS1 and SOS2. Conserved amino acids are colored according to Clustal colors and shaded according to the conservation levels. Residue numbers refer to those of RAPGEF1. **b**, Alphafold Multimer screen between KRAS and GEF proteins. **c**, Nucleotide exchange assay of rSOS and rRAPGEF1 with KRAS. R. protein always refers to the respective recombinant protein in each panel.

**Extended Data Figure 6.**
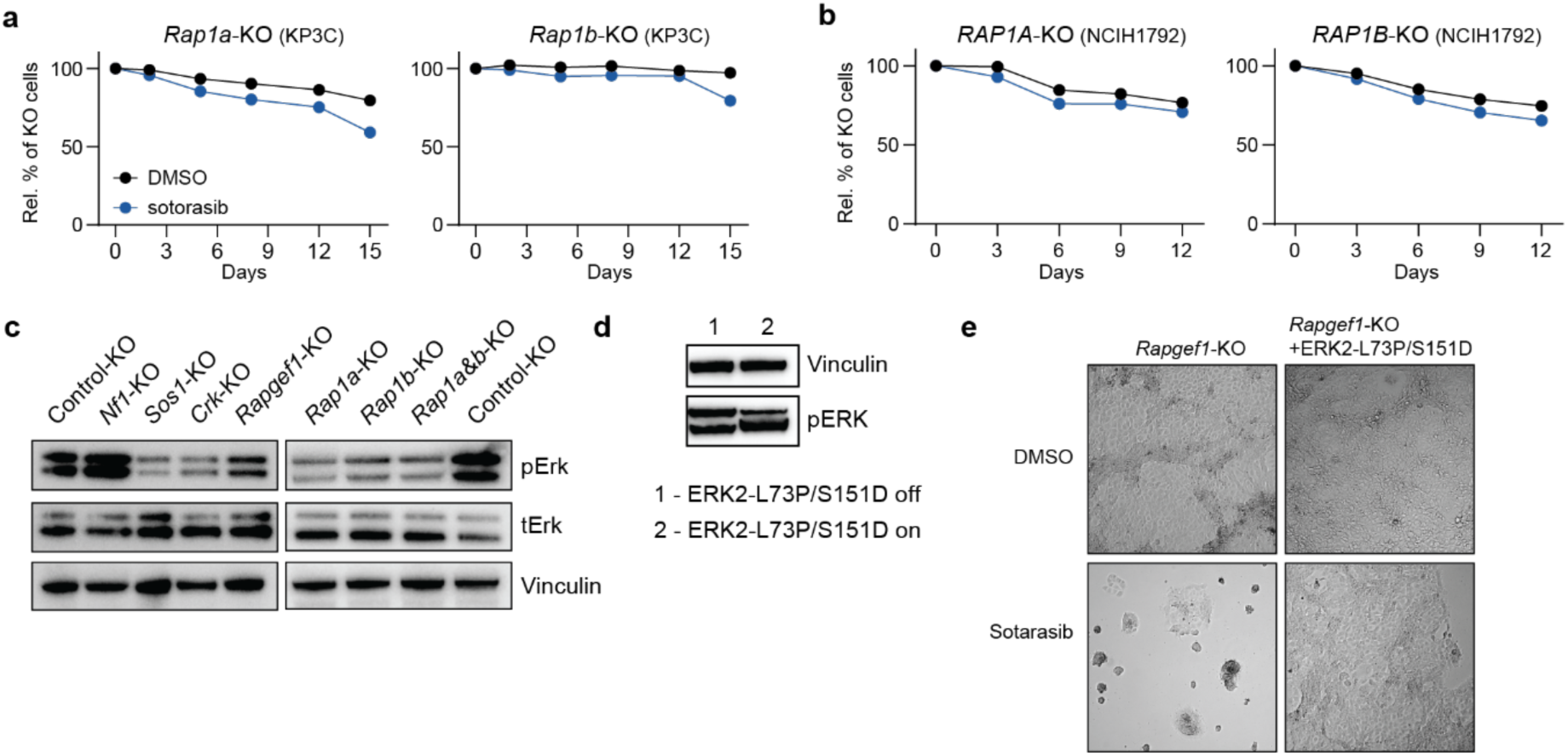
RAPGEF1 loss leads to a more sustained suppression of the KRAS-MAPK signaling pathway. **a-b**, Competitive growth assay in RAP1A or RAP1B-KO cells ± 80 nM sotorasib. **c,** Immunoblot of KP3C KO panel after 48h of 100 nM sotorasib treatment. **d,** Immunoblot before and after of doxycycline-inducible expression of ERK2-L73P/S151D. **e,** Representative images related to sotorasib dose-response assay in Fig. 5i.

In NCIH1792 cells, loss of RAPGEF1 led to a similarly profound and durable phospho-ERK suppression upon sotorasib treatment, which was also accompanied by high levels of cleaved caspase-3 (**Fig. 5e**). In contrast to KP3C, RAPGEF1 had a clear impact on the initial transcriptional response to KRASi: While RAPGEF1-proficient cells showed only a moderate downregulation of known RAS/MAPK targets, this primary response was much more pronounced in *RAPGEF1*-KO cells (**Fig. 5f-g**), suggesting that RAPGEF1 contributes to ERK/MAPK activation already at baseline in NCIH1792 cells.

RAPGEF1 is one of 34 guanine nucleotide exchange factors (GEF) encoded in the human genome that has been characterized as a canonical GEF of RAP1^44^. Sequence alignment with the canonical KRAS GEFs SOS1 and SOS2 revealed conservation in the catalytic RAS-GEF domain (**Extended Data Fig. 5a**). Moreover, Alphafold-Multimer predictions indicated a high interaction score between KRAS and RAPGEF1 comparable to SOS1, which prompted us to investigate whether RAPGEF1 could directly bind and activate KRAS (**Extended Data Fig. 5b** and Supplementary Table 2). To functionally test this, we performed a nucleotide exchange assay using recombinantly expressed RAPGEF1 and a fluorescently labeled analog of GDP (MANT-GDP^45^). In contrast to recombinant SOS1, RAPGEF1 did not induce the release of the MANT-GDP reporter from KRAS (**Extended Data Fig. 5c**), indicating that it does not act as a GEF for KRAS. This notion is further supported by our finding that loss of RAPGEF1 sensitizes to both active-state KRAS^G12C^ and pan-RAS inhibitors (**Fig. 4f,k** and **Extended Data Fig. 4h**).

An alternative mechanism could involve crosstalk between focal adhesion and RAS/MAPK signaling. To test this in our model, we knocked out both RAP1 paralogs alone or in combination and performed competitive proliferation assays under KRASi treatment. While single knockouts had no effect, combined loss of *RAP1A* and *RAP1B* sensitized both murine and human lung cancer cells to sotorasib (**Fig. 5h, Extended Data Fig. 6a,b**). In addition, knockout of Rap1a/b or Crk, an upstream activator of Rapgef1, delayed the reactivation of pERK following KRAS inhibition (**Extended Data Fig. 6c**). Ectopic expression of a constitutively active ERK2 mutant (ERK2-L73P/S151D) rendered *Rapgef1*-KO cells insensitive to sotorasib (**Fig. 5i** and **Extended Data Fig. 6d,e**), further supporting a model where RAPGEF1/RAP1 limits sensitivity to KRASi by reactivating ERK/MAPK signaling through a direct pathway crosstalk (**Fig. 5j**).

### RAPGEF1 loss confers sotorasib sensitivity and delays resistance in vivo

To determine whether RAPGEF1 loss enhances sensitivity to KRAS inhibition in vivo, we compared the response of control and *RAPGEF1*-KO NCIH1792 xenografts to sotorasib treatment (**Extended Data Fig. 7a**). Contrary to modest and transient responses of control tumors, *RAPGEF1* deficient tumors exhibited deeper and more durable responses, resulting in nearly complete tumor regression. Using HCC44 xenografts, *RAPGEF1*-KO tumors displayed enhanced initial responses and delayed relapse under standard (100 mg/kg qd) and reduced (25 mg/kg qd) dosing regimens compared to control knockout backgrounds (**Fig. 6a,b** and **Extended Data Fig. 7b,c**). These effects were recapitulated in an immunocompetent syngeneic lung cancer model, in which KP3C cells expressing control or *Rapgef1*-targeting dual-sgRNAs were intravenously injected into mice. Following doxycycline-induced in vivo editing and sotorasib treatment, *Rapgef1*-deficient tumors showed robust and durable regression compared to controls (**Fig. 6c-f** and **Extended Data Fig. 7d**).

**Figure 6.**
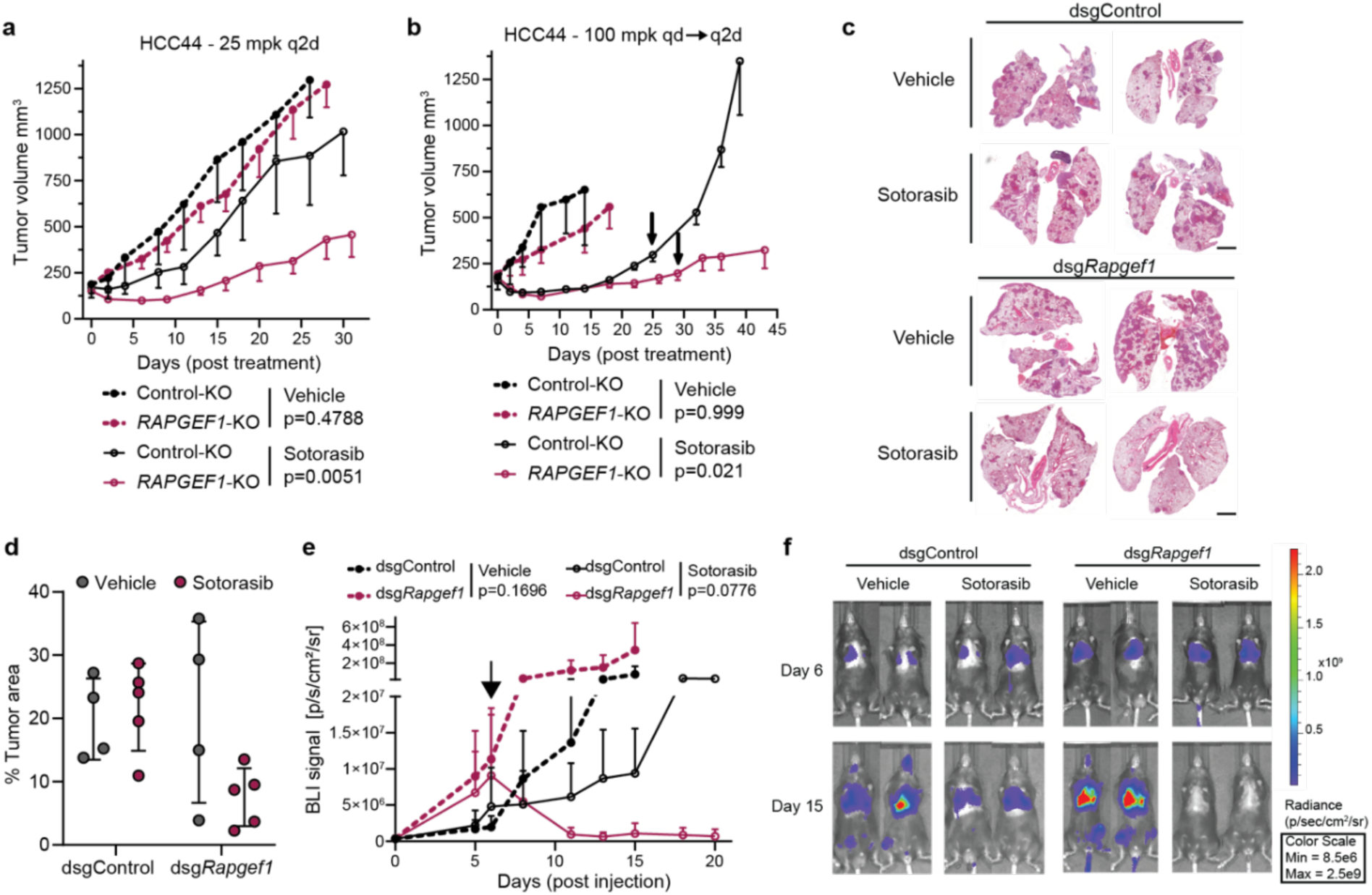
RAPGEF1 loss confers sotorasib sensitivity in KRAS^G12C^-driven tumors and delays resistance emergence in vivo. **a-b**, Subcutaneous injection of dual-sgRNA transduced HCC44 human lung cancer cells. (a) Treatment with 25 mg/kg sotorasib q2d. Data are presented as mean +/- SEM, n=5 /group. (b) Treatment with 100 mg/kg initially qd, then q2d arrows indicate dose-schedule switch. Data are presented as mean +/- SEM, n=4 /group. **c,** Representative H&E-stained lung sections after injection of dual-sgRNA transduced KP3C lung cancer cells ± sotorasib. Scale bar 1 mm. **d,** Quantification of tumor area over total lung area in (c). n=4-5 /group. **e,** Tumor burden of dual-sgRNA transduced KPC3C lung cancer cells ± sotorasib quantified over time through bioluminescence imaging. Data are presented as mean +/- SEM, n=3-5 /group. **f,** Representative IVIS images with bioluminescence signal at day 6 (start of treatment) and day 16 (vehicle endpoint) of dual-sgRNA transduced KP3C lung cancer cells in immuno-competent mice.

**Extended Data Figure 7.**
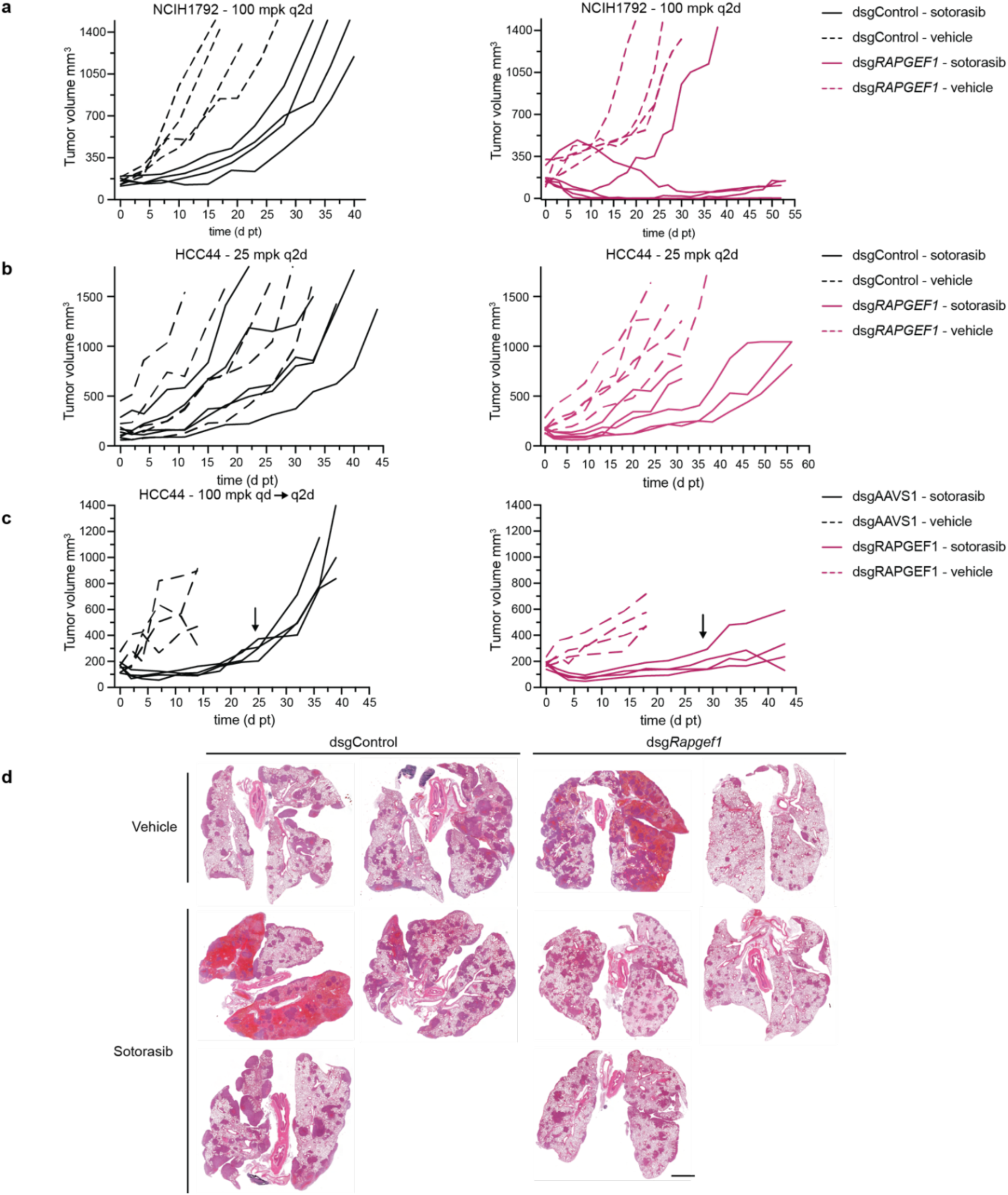
RAPGEF1 loss confers sotorasib sensitivity in KRAS^G12C^-driven tumors and delays resistance emergence in vivo. **a**, Tumor growth curves of Control versus *RAPGEF1*-KO NCIH1792 cells in NSG mice ± sotorasib (100 mg/kg q2d) treatment. n=4-5 mice /group. **b-c,** Subcutaneous injection of dual-sgRNA transduced HCC44 human lung cancer cells. (b) Treatment with 25 mg/kg sotorasib q2d. (c) Treatment with 100 mg/kg initially qd then q2d arrows indicate dose-schedule switch; n=5 mice /group. **d,** H&E-stained sections that are not included in Fig. 6c. Lungs after injection of dual-sgRNA transduced KP3C lung cancer cells ± sotorasib. Scale bar 1 mm.

Collectively, our data show that loss of *RAPGEF1* leads to more durable responses to KRAS inhibition across different human and murine models of KRAS-driven lung and pancreatic adenocarcinoma. These findings nominate RAPGEF1 as a candidate therapeutic target for enhancing and sustaining the therapeutic effects of KRAS inhibition.

## Discussion

The ability of cancer cells to rewire mitogenic signaling pathways is a major driver of resistance to oncogene-targeted therapies^7,46^. Upon targeted inhibition of MAPK signaling components, this rewiring can involve the activation of upstream RTKs^47,48^, the engagement of paralogous signaling molecules^49^, or the relief of negative feedback loops^50^. Ultimately, these diverse adaptation mechanisms converge to restore ERK phosphorylation and, thereby, the output of MAPK signaling. Similar mechanisms can drive resistance of KRAS-mutant tumors to KRAS inhibitors. For example, the activation of alternative RAS paralogs has been shown to override the dependence on oncogenic KRAS^5,6,42^. Our study uncovers that signals that trigger a rebound of phospho-ERK upon KRAS inhibition can originate from RAS-GTPases outside of the canonical RAF/MEK/ERK pathway. Specifically, we find that suppression of RAP1 signaling through RAPGEF1 ablation leads to sustained phospho-ERK suppression upon KRAS inhibition, resulting in more profound and, in some cases, curative responses to sotorasib treatment in vivo.

A crosstalk between MAPK and RAP1-dependent signaling cascades has been described in various tissue contexts and developmental processes. Genetic studies in *Drosophila* revealed that a gain-of-function allele of the RAPGEF1 ortholog C3G results in severe developmental defects that closely mimic RAS/ERK hyperactivation phenotypes^51^. Remarkably, these defects could be fully rescued by hypomorphic alleles of either RAS or ERK, indicating that ERK activation is the main output of RAPGEF1/C3G in *Drosophila* development. In mammalian tissues, RAPGEF1 and RAP1A/B are also required for sustained ERK signaling - for example, during neuronal differentiation^52,53^ and phosphate-induced ERK activation in vascular smooth muscle cells^54^. Given the broad relevance of this signaling axis, it is plausible that cancer cells hijack active RAP1A/B as an alternative input for RAF activation under KRAS inhibition. Previous studies indicated a possible crosstalk between focal adhesion and MAPK signaling pathways through interaction between RAP1 and RAF proteins, including BRAF and RAF1^52,53^. However, the precise molecular mechanism by which RAP1 promotes RAF-MEK-ERK reactivation following KRAS inhibition, including the relative contributions of individual RAF isoforms, requires further investigation.

Results of our systematic drug modifier screens in human and murine KRAS^G12C^-driven models also illustrate the extreme heterogeneity and context dependency of genetic interactions with KRAS inhibitors. While RTKs emerged as prominent dependencies upon KRAS inhibition in vitro, different cell lines relied on distinct RTKs, and these dependencies changed radically in syngeneic tumors in vivo. Similarly, dependencies on EXT1 and other heparan sulfate biosynthesis enzymes, which are known to modulate RTK activity, did not validate in vivo. Of note, we did not detect previously reported sensitizing interactions between KRASi and YAP1 or other Hippo signaling components^30–32,37,55,56^, potentially because this pathway is a dependency in untreated cells in three of the four investigated models. Together with variable effect sizes reported in prior studies^30,31,56^, these findings suggest that synergies between KRAS and YAP/TEAD inhibition are also context-dependent. A similar pattern emerged for RAPGEF1 and other focal adhesion pathway members, which represented the most consistent class of sensitizing hits across our comparative screens, despite substantial variation in effect sizes between models. While Rapgef1 suppression strongly sensitized all three investigated murine models to sotorasib treatment, these effects were more variable in KRAS^G12C^-driven human cancer cell lines. This may reflect the higher genetic complexity of human models, differences in signaling inputs, or loss of RAP1 activity upon prolonged cell culture. Nevertheless, the pronounced effects of RAPGEF1 loss on ERK phosphorylation and sotorasib sensitivity in murine and selected human models suggest that the RAP1-MAPK crosstalk represents an important and, in some contexts, dominant adaptation mechanism to KRAS inhibition.

While in-vivo drug sensitizer screens provide a promising approach for developing rational combination therapies, they remain technically challenging. Beyond insights into the adaptation to KRAS inhibitors, our study lays out an experimental framework for the design and execution of such screens. The limited complexity of libraries that can be represented in vivo under therapeutic pressure necessitates a pre-selection of candidate genes. Basing this selection on functional data from genome-wide CRISPR screens in reductionist cell culture models provided a rich source of candidate genes while enabling the construction of compact, pre-validated sgRNA libraries for in vivo screening. Including non-overlapping hits from comparative screens across several human and murine cell line models can help to recover drug modifier interactions that have been lost in individual models during long-term culture. Our study further shows that drug-adapted states leading to tumor relapse in vivo are preserved during short-term culture, which opens opportunities for probing associated dependencies systematically through genome-wide screens.

In conclusion, our work establishes an experimental approach that integrates sequential in vitro and in vivo screens in treatment-naïve and treatment-resistant models to characterize genetic determinants of drug response in vivo. Applied to sotorasib, this approach revealed RAPGEF1/RAP1 as a key source of compensatory ERK activation upon KRAS inhibition, illustrating how signaling redundancy sustains biological resilience and limits the efficacy of targeted therapies.

## Acknowledgments

We are grateful to all members of the Zuber and Obenauf laboratories and J. Popow for experimental advice and critical discussions. We thank Anna Köferle and Manfred Kögl for sharing Cas9 expressing cell lines. We thank M. Gmachl and S. Brandl for help with the execution of the nucleotide exchange assay. We thank A. Schleiffer for help with bioinformatic analysis and J. Fallmann for help with the WES analysis. This work was supported by the Protein Technologies Facility at the Vienna BioCenter Core Facilities (VBCF), the VBCF Histology Facility and the Mass Spectrometry Facility. We thank the IMP/IMBA BioOptics flow cytometry team; the IMP/IMBA Comparative Medicine Facility for mouse colony maintenance; the VBCF-NGS team for deep sequencing services; R. Heinen and the IMP/IMBA Molecular Biology Service for continuous support. During the preparation of this manuscript, language was improved using ChatGPT (OpenAI) and DeepL. The authors reviewed and revised all content to ensure accuracy and originality.

## Author contributions

B.S. and J.Z. conceived and planned this project; B.S. and J.B. designed and conducted experiments with help from B.K., J.R. and K.S.. B.S., J.B. and J.Z. analyzed and interpreted original data; M.F., V.V., R.K., J.G., S.M. established critical reagents and/or methodology; M.d.A. and A.C.O. provided critical input on experimental designs and data analyses and F.A. performed bioinformatic analyses. B.S., J.B. and J.Z. cowrote the manuscript with input from all co-authors.

## Methods

### Cell culture

EPP2C, KP3C, MIAPaCa-2 (ATCC-CRL-1420), NCIH358 (ATCC-CRL-5807), LLC-NRAS^-/-^, KP1, Lenti-X (Clontech, 632180), PLAT-GP cell lines were cultured in DMEM high glucose (4.5g/L) supplemented with 10% FBS (Sigma-Aldrich), 1x Penicillin-Streptomycin (Sigma, P0781), 5 mM GlutaMAX (Gibco). NCIH1792 (ATCC CRL-5895), HCC44 (ACC 534), NCIH23 (ATCC CRL-5800) cells were cultured in RPMI 1640 (Gibco) supplemented with 10% FBS and 1x Penicillin-Streptomycin (Sigma, P0781). All cells were cultured at 37°C and 5% CO2. Cells were regularly tested for mycoplasma contamination, and identity was authenticated via STR profiling. EPP2 cells were generated previously in our lab^57^. (L)KPC3/(L)KP3 and (L)KP1 cells were a generous gift from Francisco Sánchez-Rivera.

### KRAS allele switch

To generate murine cancer cell lines harboring the KRAS^G12C^ mutation for orthotopic transplantations, we have switched the Kras^G12D^ alleles of the KPC97,131 mouse-derived pancreatic (EPP2) and lung cancer line (KP3) to KRAS^G12C^ via CRISPR/Cas9 mediated homology-directed repair according to Zafra et al.^58^. Briefly, a G12D-specific sgRNA (GTGGTTGGAGCTGATGGCGT) was delivered via lipofection, either co-delivered with recombinant Cas9 protein or alongside induction of endogenous Cas9 expression. The HDR template (single-stranded DNA encoding the G12D-to-G12C substitution and a silent SphI restriction site) was included in the same lipofection mixture. Two to three days later, positively transfected cells were single-cell sorted into 96-well plates, with or without MRTX1133 selection. After expansion, genomic DNA was extracted (lysis buffer: 50 mM KCl, 1.5 mM MgCl₂, 10 mM Tris-HCl pH 8.3, 0.45% NP-40, 0.45% Tween-20, 100 μg/ml Proteinase K), and the targeted locus was PCR-amplified. PCR products were either directly analyzed or digested with SphI and resolved on a 1.5% agarose gel. Clones showing SphI digestion (indicating successful HDR integration) were further validated by Sanger sequencing. Final clones were confirmed for loss of KRAS^G12D^ and acquisition of KRAS^G12C^ via Immunoblotting, deep sequencing, or whole-exome sequencing.

Complementary oligonucleotides used for cloning sgRNAs

mKras-G12D-A: CACCGTGGTTGGAGCTGATGGCGT

mKras-G12D-B: AAACACGCCATCAGCTCCAACCAC

Genotyping primers

mKras_F4: GTTACCTCTATCGTAGGGTC

mKras_R4: ACACAAAGGTGAGTGTTAAAATATTGA

HDR ssDNA templates

AGTTGTATTTTATTATTTTTATTGTAAGGCCTGCTGAAAATGACTGAGTATAAGCTTGTGGTGG

TTGGAGCATGCGGTGTAGGCAAGAGCGCCTTGACGATACAGCTAATTCAGAATCACTTTGT

GGATGAGTATGACCC

### Cas9 cell line generation

Cas9 clones (EPP2C, KP3C, KP1, LLC, NCIH358, NCIH1792, MIAPaCa-2) were generated as previously described^34,59^. In brief, cells were transduced with pLentiv2-TRE3G-Cas9-P2A-GFP or BFP-PGK-BlasticidinR and pWPXLd-EF1αs-rtTA3-IRES-EcoR-PGK-HygromycinR or -PuromycinR (RIEH or RIEP) or with an all-in-one: TRE3G-Cas9-P2A-BFP-PGK-rtTA3 backbone for CRISPR-KO and the RIEP with pRRL_T3G_dCas9-VPR-P2A-eBFP2 for CRISPR-activation experiments. Cas9 expression was induced with 0.2 µg/mL to 0.5 µg/mL of doxycyline (Sigma-Aldrich) and single cells positive for Cas9 induction (GFP+ or BFP+) were sorted by FACS. Individual clones were tested for tightness of the TRE3G promoter and for editing efficiency in competitive proliferation assays. Cas9-stable lines (HCC44, NCIH23) were transduced with pLV-EF1a-Cas9-P2A-Puro and selected with puromycin (2 µg/mL).

### Compounds

Sotorasib, divarasib, RMC-6236, RMC-6291 and MRTX1133 were purchased from MedChemExpress (USA) and dissolved in DMSO for in vitro use. For in vivo experiments, sotorasib was dissolved in 0.5% Natrosol (Sigma-Aldrich).

### Dual-sgRNA library design

Dual-sgRNA selection was performed in R using a multi-step pipeline that integrated diverse data sources and applied stringent filtering and scoring criteria. Genome-wide sgRNA predictions were taken from Michlits et al.^60^ and validation scores were derived from published and in-house CRISPR screens. Only the longest transcript per protein-coding gene (NCBI GRCh38.p13) was retained. Microhomology scores were calculated using the Python implementation of the inDelphi model^61^. sgRNAs were excluded if they contained cloning-incompatible restriction sites (PacI, BsmBI, BbsI, PmeI, EcoRV), poly-A motifs (AATAAA, ATTAAA), or oligo-T stretches (TTTT). Remaining sgRNAs were grouped by gene and ranked based on validation, on-target activity, and off-target potential. Transcript mapping was used to determine cutting positions and pairwise genomic/transcript distances to assess frameshift likelihood and proximity.

A custom guide-picking algorithm iteratively selected sgRNA pairs per gene, prioritizing those that induced frameshift mutations, targeted the same exon, were within 1 kb, and had high cleavage activity. If no such pairs met these criteria, we progressively relaxed distance and activity thresholds. sgRNAs with minimal off-target effects and low microhomology potential were favored. Dual-sgRNA pairs were classified into four tiers based on guide validation status, cleavage activity, off-target effects, proximity, and predicted frameshift potential. Each pair was assigned a composite score, and penalties were applied for suboptimal features. Prediction scripts and outputs are available upon request.

### Dual-sgRNA library cloning

The dual-sgRNA library recipient plasmids were generated by modifying the sgRNA-ETN^60^ backbone with a murine U6 promoter, spacer, and alternative tracer^62^. An insert comprising Tracer1-spacer-hU6 was synthesized by Twist Biosciences and cloned into the pGEMT cloning vector (Promega). Library construction proceeded in two sequential steps.

In the first step, oligonucleotides were designed to encode an Esp3I-sgRNA1-BbsI_spacer-sgRNA2-Esp3I configuration. We designed four sub pools for the human and mouse genomes by dividing each genome in half, then splitting each half according to predicted constructs 1 and 2. The oligonucleotide pools were ordered from Twist Biosciences. Each pool was amplified in 24 parallel PCR reactions (10 cycles each) using 1 ng template and NEB Phusion High-Fidelity Polymerase. Amplicons were purified using the QIAquick PCR Purification Kit (Qiagen) following the manufacturer’s protocol and used for Golden Gate Assembly. For each pool, 12 parallel cycle-cut-ligation reactions were assembled containing 10 ng purified dual-sgRNA amplicon, 200 ng Esp3I (NEB)-precut and column-purified dual-sgRNA-mU6-PT3-ETN recipient vector, 1 μL FastDigest Esp3I (Thermo Fisher Scientific), 1 μL T7 Ligase (New England Biolabs), 2 μL FastDigest buffer (Thermo Fisher Scientific), 1 mM dithiothreitol (Roche), and 1 mM ATP (Thermo Fisher Scientific) in a final volume of 20 μL. Thermocycler conditions were: 37 °C for 5 min, 23 °C for 5 min, 40 cycles; followed by 2 h at 37 °C. Reactions were stored at 4 °C. Pooled ligation products were purified by phenol extraction, precipitated with ethanol, and electroporated into ElectroMax DH10B cells (Thermo Fisher Scientific) using a BioRad Pulser II (BioRad) as per the manufacturer’s instructions and serial dilutions were plated to determine colony numbers. To ensure sufficient library complexity, each sub pool was cloned with a minimum of 5,000 bacterial colonies per dual-sgRNA insert. Transformed bacteria were cultured on LB agar with 100 µg/ml ampicillin at 32 °C for 16 h. Colonies were then scraped, resuspended in LB, and expanded at 220 rpm and 32 °C for 4–6 h under antibiotic selection. Plasmid DNA was purified using the Macherey-Nagel NucleoBond Midi Prep Kit.

In the second step, pGEMT-Tracer1-spacer-hU6 plasmids were digested with BbsI-HF (NEB) and the insert was gel-purified. Intermediate oligo-containing library pools were likewise pre-digested with BbsI-HF and purified. For each reaction, 100 ng of the linearized library pool was ligated with 20 ng of Tracer1-spacer-hU6 in a cycle-cut-ligation reaction, using the same protocol as above but substituting FastDigest BpiI (Thermo Fisher Scientific) as the restriction enzyme. Downstream steps including purification, electroporation, bacterial expansion, and plasmid preparation were identical to those described above. Sub pools were combined at equimolar ratios to generate the complete genome-wide human and mouse dual-sgRNA libraries.

### Drug modifier in vitro CRISPR screens

Cells were transduced with a mouse or human genome-wide dual-sgRNA library-lentivirus at a low MOI (0.1) so that each infected cell carries only one sgRNA. Infected cells were selected via antibiotic treatment (G418, 250 µg/ml, Gibco). Then cells were expanded to keep a 500-1000X representation of the library. Cas9 expression was induced via doxycycline treatment, and after two-three days, cells were split into DMSO and sotorasib-treated conditions in technical duplicates. Drug concentrations and growth inhibitions are summarized in Supplementary Table 1. After 12-14 population doublings for the DMSO controls, all conditions were harvested and NGS libraries were prepared from the isolated gDNA.

### Generation of next-generation sequencing libraries

Genomic DNA was isolated by cell lysis (10 mM Tris-HCl, 150 mM NaCl, 10 mM EDTA, 0.1% SDS), proteinase K treatment and DNAse-free RNAse digest (10977035, Thermo Fisher Scientific), followed by two rounds of phenol extraction and 2-propanol precipitation. Isolated gDNA was subjected to several freeze–thaw cycles before polymerase chain reaction (PCR) amplification of the sgRNA cassette. Barcoded NGS libraries for each sorted population were generated using a two-step PCR protocol. The first PCR was performed using 0.2 μL of AmpliTaq Gold (4311820, Invitrogen) in 50 μL reactions containing 2 μg of genomic DNA. For each sample, the resulting PCR products were pooled and purified using in-house magnetic purification beads and used as input for a second PCR introducing the standard Illumina adapters using 3 ng of DNA template. The final Illumina libraries were pooled and sequenced on a NovaSeqX 10B XP flowcell PairedEnd 150 bp - single lane platform (Illumina). Primers used for both PCR steps are listed in Supplementary Table 3.

### Animal experiments and ethics

Mice were maintained under pathogen-free conditions at 22 ± 1 °C with 55 ± 5% humidity, following a 14-hour light and 10-hour dark cycle. Within each experiment, age (8-32 weeks) and sex-matched groups were used. B6(Cg)-Rag2tm1.1Cgn/J or B6.Cg-Rag2tm1.1Cgn/J Ly5.2 (Rag2^−/−^), NOD.Cg-Prkdcscid Il2rgtm1Wjl/SzJ (NSG) mice were obtained from the Vienna Biocenter in-house breeding facility. B6.cCas9.Col1a1-Luc mice were bred by crossing of B6.129-Gt(ROSA)26Sortm1.1(CAG-cas9*,-EGFP)Fezh/J and C57BL/6NTac-Col1a1tm4480.1(CAG-Fluc-P2A-EGFP) Tac mice. All mouse experiments were performed according to our license approved by the Austrian Ministry (GZ: 340118/2017/25, GZ: MA 58-527308-2024-7, GZ: MA58-2260492-2022-22, 2025-0.166.514, 2020-0.648.599 and their amendments). Mice were euthanized when the humane end point was reached (weight loss > 20%, signs of distress and pain, mice with necrotic tumors, or when tumor size reached >1,500 mm^3^).

### In vivo CRISPR screens

For the pilot studies a) for the KP3C model we have injected 300k cells per mouse infected with a 6sg genome-wide library containing approx. 120k guides without editing b) for the EPP2C model we have transduced with a 10k library without editing and injected 1 mio cells/ mouse. For EPP2C, treatment (100 mg/kg sotorasib qd p.o.) started at day 13. At the endpoint (d23 for EPP2C and d12 for KP3C) we have counted how many unique guides we can identify as approximate to the library size that can be represented per mice.

For the EPP2C focused in vivo screen, library transduced cells were transplanted orthotopically (1 mio/mouse), at day 6 they were put on doxycycline treatment administered via the drinking water (4g/L) for 3 days. At day 8, the treatment started (20 mg/kg sotorasib q.d. p.o.) after bioluminescence imaging (BLI) and splitting mice into cohorts with comparable parameters respective of tumor size, mouse weight and gender. At day 14 all mice were sacrificed, pancreases were harvested and dissociated into single cell suspension using the MACS mouse tumor dissociation kit (Miltenyi Biotech) and the GentlMACS (Miltenyi Biotech) using the mTDK_2 program. Bulk cell pellet was used for NGS library preparation as described above.

For the KP3C focused in vivo screen, pre-edited library transduced cells were transplanted orthotopically (300.000/mouse). At day 6, the treatment started (50 mg/kg sotorasib q.d. p.o.) after BLI and splitting mice into cohorts with comparable parameters respective of tumor size, mouse weight and gender. Vehicle mice were sacrificed at day 11 and sotorasib-treated ones at day 13, lung were harvested and dissociated into single cell suspension using Liberase TL (Roche, 118100) and DNAse I (Worthington, LS002139) 90 min 270 rpm incubation in a bacterial shaker at 37 °C. Cells were plated in cell culture for a few days to clear out non-cancerous cells. NGS libraries were then prepared from the tissue culture cell pellets as described above.

### CRISPR screen NGS library processing

Dual sgRNA CRISPR Screens were analyzed with a custom-made workflow that takes paired-end sequencing data, stored as bam or fastq files, as input. In brief, raw sequencing reads were processed using the dual-crispr-process-nf Nextflow workflow, available at https://github.com/ZuberLab/dual-crispr-process-nf. Analyses steps include the detection of the constant sequence (forward read: ATATCCCTTGGAGAAAAGCCTTGTTT, reverse read: CTTGCTATGCACTCTTGTGCTTAGCTCTGAAAC), located between the sample-specific barcode and the sgRNA-sequence, via cutadapt (v4.5)^63^, followed by the removal of any sequence upstream of the barcode. Next, sample demultiplexing was performed with cutadapt, using the barcode sequence located at the 5’ end of each read. Demultiplexed reads were further trimmed to remove the barcode sequence as well as the constant sequence from the beginning of each read, before the 21-nucleotide long sgRNA sequence was extracted. In preparation of the read mapping reference, all sgRNA sequences were extended, if necessary, to have a fixed length of 21 nucleotides. Padding was performed with a GTT at the end (forward read) or ACC at the beginning (reverse read), before creating an index for Bowtie2 (v2.5.2)^64^. Subsequently, the processed reads were aligned with Bowtie2 and quantified with Subread’s featureCounts (v2.0.6). Read counts of each sample were arranged to produce a guide-by-sample matrix. Quality control of the reads was performed with FastQC (v0.12.1) and further integrated by MultiQC (v1.18)^65^. Detailed parameter settings used for each tool can be viewed in the github repository.

### Statistical analysis of in vitro CRISPR screens

A TSV text file, indicating the sample-IDs of the respective treatment and control samples for each comparison, was produced and together with the raw read count table used as input for the statistical analysis. Calculation of enrichment or depletion of sgRNAs as well as statistics for each comparison was performed with MAGeCK (0.5.9)^66^. The analysis was done with an established Nextflow pipeline called crispr-mageck-nf, that is publicly available at https://github.com/ZuberLab/crispr-mageck-nf. First, sgRNAs in control samples with counts lower than 5 percent of the median count in that sample were filtered out prior analysis. SgRNA raw read counts were normalized using median normalization and log_2_ fold changes (LFCs) were calculated by taking the mean of normalized read counts from the treatment sample replicates over its mean reference. P-values and false discovery rates (FDRs) were calculated by MAGeCK. For comparisons that specified DMSO-treated endpoint samples as reference (sgRNAs already depleted), MAGeCK’s variance estimation was done using the corresponding T0 replicates, where available. To assess screen reproducibility, Pearson correlation coefficients (r) were calculated between screen replicates using stat_cor(method = “pearson”) (ggpubr, R). Replicate screens showed strong concordance (Pearson’s r: EPP2C, DMSO = 0.96; KP3C, DMSO = 0.93; MIAPaCa-2, DMSO = 0.93; NCIH358, DMSO = 0.96), supporting high screen quality and reproducibility. To directly compare LFCs between the screens, we applied a scaling approach correcting for the different dynamic ranges of the screens with the following formula: (gLFC_merged - median_ctrl_gLFC_merged) / (median_essential_gLFC_merged - median_ctrl_gLFC_merged). Essential genes were filtered out from the analysis to identify and plot sensitizing hits (>-2.5 lfc in the DMSO versus T0 comparison).

### Statistical analysis of in vivo CRISPR screens

The analysis of the in vivo CRISPR screens was conducted following a structured workflow, incorporating data loading, preparation, normalization, quality control, statistical analysis, and visualization. Normalization of the count data was performed using Counts Per Million (CPM) normalization. For further analysis a pseudocount of one was added. Sample quality control was an essential step and was based on the count median and standard deviation per sample as well as control-sgRNA dropout fraction. Those fractions were calculated for each sample individually to identify and exclude low-quality samples with high control-sgRNA dropout rates over 33%. A control sgRNA was considered dropping out, if its representation was lower than 20% of the median count of control sgRNAs in the T0 sample. Only samples fulfilling these criteria were considered for further analysis. Each remaining endpoint sample was compared to the T0 sample. Here, sgRNAs with a low representation (5% of the median count) in the T0 sample, were filtered out. Log2-Fold Change (LFC) of sgRNAs were calculated for dropout (endpoint) samples against the T0 samples. LFC tables were generated, including annotations for control, essential, and non-essential genes. The list of essential and non-essential genes was taken from Schmoellerl et al.^67^. Olfactory receptor genes were used as control.

LFC values were scaled equally between -1 (essential) and 0 (control). For that, the median of all control genes was subtracted from each LFC prior dividing it by the difference of the median of all essential genes and the median of all controls. Finally, this scaled LFC was factorized by -1 to ensure the scaling between -1 and 0. P-values were calculated for each sgRNA/gene using Welch’s t-test, both for depletion and enrichment, by testing the sgRNA/gene LFCs of all considered samples against the control sgRNA/gene LFCs. P-values were adjusted using the Benjamini & Hochberg method (FDR) to account for multiple comparisons. LFCs were averaged per sgRNA/gene and centered by subtracting the median LFC of control genes.

For an integrated analysis we computed a per gene mean LFC values based on the inhibitor vs vehicle comparison across the in vitro and the in vivo screening data sets in both murine models. Genes lacking a LFC in all screens were excluded from our analysis. For the rank plot, genes were listed by mean LFC in ascending order.

### Virus production and transductions

For Lentivirus generation, 80-90% confluent Lenti-X cells were co-transfected with lentiviral plasmids, pCMVR8.74 helper (Addgene plasmid no. 22036) and pCMV-VSV-G (Addgene plasmid no. 8454) envelope plasmids using polyethylenimine (PEI) transfection (MW 25,000, Polysciences) with the ratios 4:2:1. For retrovirus generation, 80-90% confluent Platinum-GP cells were transfected with retroviral plasmid, pCMV-Gag-Pol Vector (Cell Biolabs), and pCMV-VSV-G (Addgene plasmid no. 8454) envelope plasmids using polyethylenimine (PEI) transfection (MW 25,000, Polysciences) with the ratios 3:2:1. Cells were washed approx. 12 hours after transfection and viral supernatant was harvested 24 h and/or 48 h post transfection. Supernatants were clarified via centrifugation or with a 0.45 μm filter. Target cells were infected in the presence of 4 μg/ml polybrene (Sigma-Aldrich).

For mutant ERK2 expression pTURN-His6-ERK2-L73P/S151D-PuroR doxycycline inducible retroviral plasmid was used for virus generation (ERK2 sequence from Rattus norvegicus). Cells were induced at a doxycycline concentration of 5 μg/mL.

### sgRNA-mediated knockout or overexpression

sgRNAs were ordered as a forward and reverse complement oligonucleotide from Sigma or Microsynth, including cloning overhangs.

Oligo_1_sense: cacc-oligo

Oligo_1_antisense: aaac- reverse-complement oligo

Oligo_2_sense: cttgttt-oligo-gttta

Oligo_2_antisense: ctctttaaac-reverse-complement oligo – aaa

For cloning, oligonucleotides were first annealed and phosphorylated using T4 PNK (NEB) in T4 DNA ligase buffer containing ATP. After 30 min incubation at 37 °C, reactions were heated to 95 °C for 5 min and then slowly cooled to room temperature. Subsequently, 1 μL of each oligo (1:200 dilution) was combined with CutSmart buffer (NEB), 100 ng of undigested dual-sgRNA backbone (Supplementary Table 4), 0.5 μL BbsI-HF (NEB), 1 μL Esp3I (NEB), 1 μL T4 DNA ligase (400 U/μL; NEB), and ATP to a final concentration of 1 mM in a 20 μL total volume. Ligation reactions were cycled (37 °C for 5 min, 16 °C for 5 min, 12 cycles), followed by a final incubation at 37 °C for 20 min. Five microliters of the reaction were transformed into NEB Stable competent cells and plated on LB-ampicillin agar. Colonies were picked the next day for minipreps (in-house kit), and plasmids were verified by Sanger sequencing (in-house) prior to lentivirus production. sgRNAs targeting the AAVS1 locus for human and the Chr1 locus for murine cell lines were used as negative controls.

### shRNA-mediated knockdown

Short hairpin RNAs (shRNAs) were designed using the splashRNA algorithm^68^. For cloning, 97-mer oligonucleotides (IDT Ultramers) encoding the respective shRNAs were PCR-amplified using the following primers:

miRF-Xho-fwD:

5′-TAACCCAACAGAAGGCTCGAGAAGGTATATTGCTGTTGGCAGTGAGCG-3′

miRF-EcoRI-rev:

5′-AAACAAGATAATTGCTCGAATTCTAGCCCCTTGAAGTCCGAGGCAGTAGGCA-3′

with Q5 High-Fidelity 2× Master Mix (NEB). PCR reactions (50 µl) contained 0.05 ng oligonucleotide template and 500 nM of each primer. Cycling conditions were: 98 °C for 30 s; 33 cycles of 98 °C for 10 s and 72 °C for 30 s; followed by a final extension at 72 °C for 2 min. PCR products were cloned into the shRNA vector (UT4RFB-pRRL-UCOE-TRE3G-iRFP670-miRF-BlastiR; modified from UT4GEPIR^69^) using XhoI/EcoRI digestion and ligation. Constructs were sequence-verified by Sanger sequencing. Cells were induced at a doxycycline concentration of 5 μg/mL for hairpin expression.

### Cell viability/dose response assays

5000-10000 of wildtype or knockout cells were seeded in 96-well plates in technical duplicates or triplicates and treated with a drug dilution series. After three days, cell viability was determined through counting single cells via flow cytometry (Agilent NovoCyte, Penteon). Cell count was determined after gating on single cells based on forward and side scatter parameters in FlowJo. Cell numbers were normalized to the DMSO-treated condition. IC50 values were calculated using a nonlinear regression model ([Inhibitor] vs. response (three parameters)) in GraphPad PRISM.

### Competitive growth assay

For competitive growth assays, Cas9-expressing cell lines were transduced with dual-sgRNA expression vectors and transduction efficiency was assessed 3-4 days post-infection. iCas9 cells were treated with doxycycline (0.5 µg/ml) 2-3 days before the experiment. Then, cells were split into DMSO and sotorasib-treated conditions. Sotorasib dose was chosen based on previous IC50 measurements, aiming for 40-70% inhibition. Percentage of dual-sgRNA positive cells was monitored every 2-4 days using flow cytometry. Data was normalized to the infection rate at the start of drug treatment.

### Crystal Violet staining

300 000 cells/ well were seeded and treated for 48h with 200 nM sotorasib for both KP3C and NCIH1792 cell lines. Before staining cells were fixed with 4% paraformaldehyde and stained with 1% Crystal Violet-Methanol solution (Merck). Plates were rinsed several times before imaging.

### FACS-based cell death analysis

Cells were seeded in triplicates (300,000 cells/well) and treated with DMSO or sotorasib (160 nM for KP3C and 80 nM for NCIH1792) for 72 hours. Then, cells were harvested, washed once with ice-cold PBS, and either stained for cleaved-Caspase 3 or for Annexin V. For Annexin V, cells were washed once in 1X Annexin V Binding Buffer (BioLegened, 422201), then stained for Annexin V (BioLegend 640906 or 640920, 5 μL per well) for 15 min at RT in the dark. Stained cells were diluted 1:5 and then analyzed on a flow cytometer (Agilent NovoCyte, Penteon). To asses cleaved-Caspase 3 levels, cells were first fixed and permeabilized using the eBioscience™ Foxp3 Transcription Factor Staining Kit (Invitrogen, 00-5523-00) following the manufacturer’s instructions. In short, cells were incubated in 1X Fixation/Permeabilization Buffer for 60 minutes at 4°C, washed once in 1X Permeabilization Buffer, and then stained with anti-active Caspase-3 antibody (BD Biosciences, 570332, 1:400 dilution) for 60 min at room temperature. After staining, cells were washed once with 1X Permeabilization Buffer and resuspended in FACS buffer before flow cytometry analysis. Data analysis was performed using FlowJo software, and statistical comparisons were conducted using unpaired t-test.

### Live cell imaging with Incucyte

Cell death and proliferation were monitored using Incucyte Cytotox dyes (Green or NIR; Sartorius), diluted according to the manufacturer’s instructions to label membrane-compromised cells. Cells were seeded at 300,000 cells/well and treated with sotorasib (160 nM for KP3C and 80 nM for NCIH1792). Wells were imaged at regular intervals using the Incucyte SX5 (Sartorius) at 10X magnification. Same wells were imaged repeatedly overtime. The percentage of dye-positive area was normalized to total cell area at each time point to correct for differences in confluence. To visualize cumulative cell death over time, we calculated the cumulative sum of the % dye-positive area across all time points for each condition. This metric estimates total cell death burden over the course of the assay. Each condition was plated in technical replicates, with four images acquired per well per time point; the mean of the four images was used for quantification.

### Sanger sequencing of sgRNA target locus

Cells were pelleted and lysed in DNA lysis buffer (50 mM KCl, 1.5 mM MgCl2, 10 mM Tris-HCl, pH 8.3, 0.45 % NP-40, 0.45 % Tween 20, 100 μg/ml Proteinase K) and incubated 50 min at 56 °C. PCR reaction was mixed with in-house AmpliTaq master mix and 2-5 uL of cell lysate. PCR reaction was run at 58 deg annealing temperature and 30 sec elongation time for the murine Rapgef1 locus and 62 & 58 deg annealing temperature and 1 min 30 sec elongation time for the human RAPGEF1 locus. Primers used for sgRNA target site amplification are listed in Supplementary Table 5. Part of the PCR reaction was loaded on a 1.5% Agarose gel and another part was purified using an in-house DNA purification kit. Purified DNA was submitted together with primers for in-house Sanger sequencing.

### Subcutaneous transplantation of xenograft models

NCIH1792 or HCC44 cells were trypsinized, washed with cold PBS, and filtered through a 70 µm mesh to ensure a single-cell suspension. After counting, 5 million EPP2C cells were resuspended in 75 µL of sterile PBS per injection. Cell suspensions were kept on ice to ensure viability prior to injection and mixed with Matrigel (Cornig) 1:1 prior injection. Mice were anaesthetized with isoflurane and 150 µL of cell suspension/Matrigel mixture was injected using a 27G syringe. Tumor size was monitored regularly using caliper measurements to assess tumor length, width, and depth. Tumor growth curves represent repeated measurements of the same animals over time. The volume of the tumor was then calculated according to the following formula: V = w * l * d. Sotorasib treatment started once tumors reached approx. 150 mm^3^. Statistical significance for tumor growth curves was calculated by deriving per-mouse areas under the curve (AUC) using the trapezoidal method in GraphPad Prism, followed by comparison of AUC values between groups with an unpaired t-test.

### Pancreatic transplantation of EPP2C model

EPP2C cells were trypsinized, washed with cold PBS, and passed through a 70 µm cell strainer to obtain a single-cell suspension. Following counting, 1 × 10⁶ cells were resuspended in 10 µL sterile PBS per injection and kept on ice to maintain viability. Mice were anesthetized with isoflurane and placed on heating pads throughout the procedure. A small incision was made in the abdominal wall above the pancreas, which was gently externalized. Cells were injected into the main body of the pancreas using a 26G Hamilton syringe.

Mice were anesthetized with isoflurane before retro-orbital injection of 50 µL D-Luciferin (Goldbio) (30 mg/mL in PBS) or 100 µL administered i.p. (intraperitoneal). Bioluminescence signals was measured using the IVIS machine (Caliper Life Sciences) and analyzed using Living Image software (v.4.4; Caliper Life Sciences) to quantify tumor burden over time. Tumor growth curves represent repeated measurements of the same animals over time. Mice were grouped based on bioluminescence signal intensity to ensure even distribution.

### Intravenous transplantation of KP3C model

KP3C cells were trypsinized, washed with cold PBS, and filtered through a 70 µm mesh to ensure a single-cell suspension. After counting, 300,000 KP3C cells were resuspended in 100 µL of sterile PBS per injection. Cell suspensions were kept on ice to ensure viability prior to injection. Mice were placed in a restrainer, and the tail vein was warmed with a heating lamp for better visibility. Using a 27G insulin syringe, the prepared cell suspension was injected into the lateral tail vein in a single bolus. All injections were performed under sterile conditions in a biosafety cabinet.

Tumor progression was tracked via bioluminescence imaging (BLI) using the IVIS system. Statistical significance for tumor growth curves was calculated by deriving per-mouse areas under the curve (AUC) using the trapezoidal method in GraphPad Prism, followed by comparison of AUC values between groups with an unpaired t-test. Mice were anesthetized with isoflurane before retro-orbital injection of 50 µL D-Luciferin (Goldbio) (30 mg/mL in PBS). Doxycycline (2 mg/mL) was administered in drinking water from day 3 post-injection to induce gene knockout. Daily oral gavage of sotorasib (100 mg/kg) began on day 6. Mice were grouped based on bioluminescence signal intensity to ensure even distribution. Tumor growth curves represent repeated measurements of the same animals over time. Statistical significance for tumor growth curves was calculated by deriving per-mouse areas under the curve (AUC) using the trapezoidal method in GraphPad Prism, followed by comparison of AUC values between groups with an unpaired t-test. For histology lungs were harvested and fixed at day 6 post-treatment / day 15 post-injection, fixed overnight in 4 % PFA and then stored in PBS.

### In vivo resistant cell line generation

EPP2C and KP3C orthotopically transplanted tumors were treated with sotorasib (100 mg/kg qd) until human endpoint was reached. At the endpoint pancreatic tumors or lungs were digested into single cell suspensions and plated under drug pressure (400-500 nM sotorasib). Sotorasib-adapted resistant cells were constantly cultured with sotorasib which was replenished every 2-4 days after each split.

### Hematoxylin and Eosin (H&E) Staining

Formalin-fixed tissues were dehydrated and paraffin-embedded using an automated tissue processor (Donatello Series 1, Diapath) with sequential incubations in graded ethanol (2× 7 %, 2× 80 %, 2× 96 %, 2× 100 %; 1h:05 – 1h:20 each), xylene substitute (2×, 1 h), and paraffin at 50°C (3×, 1h:40 each). Paraffin blocks were embedded using a Tissue-Tek TEC station (Sakura), and 2 μm sections were cut on a Microm HM 355 S microtome (Thermo Fisher), mounted on glass slides, and dried overnight at 50°C.

H&E staining was performed using the Gemini AS automated stainer (Epredia, no-heat program). Slides were dewaxed and rehydrated (xylene substitute, graded ethanol), stained with Harris hematoxylin (3.5 min; Thermo Scientific, 6765002), differentiated (10 s HCl), counterstained with eosin Y (10 s; Thermo Scientific, 6766008), and dehydrated. Slides were air-dried and coverslipped using Eukitt neo mounting medium (O. Kindler) on a Tissue-Tek GLC coverslipper (Sakura). Digitization was performed on a Pannoramic 250 slide scanner (3.0.2.127553; P250F20J2101, 3DHISTECH).

For quantification of the tumor area, H&E images were processed using ImageJ (Fiji). The analysis was performed semi-automatically based on a standardized pipeline. Each image was opened and the spatial scale calibrated using a 1000 µm reference, corresponding to 80 pixels. Colour separation was performed using the “Colour Deconvolution2” plugin with the H&E 2 vector set, isolating the hematoxylin channel (Colour_1), which preferentially highlights tumor cell nuclei. For tumor quantification, the image was thresholded (0–142 grayscale units), converted to a binary mask, and processed using morphological operations (hole-filling and opening) to remove noise. Objects larger than 10,000 µm² were analyzed using the “Analyze Particles” tool, yielding total tumor area and the number of discrete tumor nodules. To quantify total lung tissue area, the same hematoxylin channel was thresholded more permissively (0–240 grayscale units), followed by identical binarization and cleaning steps. All contiguous regions above the 10,000 µm² size threshold were quantified to determine total lung area. Tumor burden was calculated as the percentage of tumor area relative to total lung area.

### RNA isolation

Cells were cultured with sotorasib or DMSO at 1:1000 dilution for different time periods. For the time-course experiment, both KP3C and NCIH1792 were treated with 200 nM sotorasib. For the early sotorasib treatment time point analyzed via QuantSeq cells were treated: NCIH358 10 nM, 10 nM, EPP2C 400 nM and KP3C 120 nM for 3 days. Resistant lines were constantly cultured at 400 nM sotorasib concentration. Cells were then harvested and lysed with lysis buffer from an in-house RNA isolation kit. In brief, lysates were mixed with beads and incubated with DNase I (NEB), then, RNA was isolated using a magnetic bead-based extraction protocol. RNA was eluted with nuclease-free water.

### qPCR

1 µg of RNA per sample was taken for reverse transcription using the LunaScript RT SuperMix kit (NEB) according to the manufacturer’s instructions. RT-qPCR was performed with 25 ng of cDNA per sample with an in-house produced MTD qPCR dye. The reaction was carried out in a Bio-Rad CFX384 real-time cycler and contained 2 min of initial denaturation at 95 °C, followed by 39 cycles lasting 15 s at 95 °C, 20 s at 58 °C and 20 s at 72 °C. Gene expression levels were deduced from the quantification cycles (Cq) and using the delta-delta Cq approach. Tbp was used as a mouse and GAPDH as a human housekeeping gene, primers are listed in Supplementary Table 6.

### Gene expression studies using QuantSeq and bioinformatic processing

RNA sequencing libraries were prepared with with QuantSeq 3’ mRNA kit (Lexogen) according to manufacturer’s instructions. For bioinformatic analysis, the six nucleotide long 5’ UMIs were attached to each read name with umi-tools (v1.0.0)^70^, before trimming away the UMIs plus the next four nucleotides (UMI spacer) for applicable samples, as well as 3’ adapters (stringency of 3) and bases with low quality (threshold of 25), using cutadapt (v1.18)^63^ and its wrapper tool trimgalore (v0.6.2). Read quality control was performed with FastQC (v0.11.8). The remaining reads were sample-wise aligned to the human (GRCh38.p13; GCA_000001405.28) reference genome. Mapping and subsequent filtering of 3’ UTR mapped reads was performed with slamdunk (v0.4.3)^71^. 3’ UTR regions were assembled as described previously^72^. Aligned and filtered reads were deduplicated with umi-tools (v1.0.0), based on the mapping coordinate and the UMI attached to the read name, prior to quantifying read abundances within 3’ UTR regions using featureCounts (v2.0.1)^73^. Differential expression analysis was performed with DESeq2 (v1.30.1)^74^ and LFC shrinkage was applied using the apeglm method^75^.

GO term analysis was performed with the online Metascape tool^76^. For selection of top enriching GO terms, we first sorted them by p-value, then removed redundant terms. For the protein-protein association network, overlapping hits were placed in STRING database^77^ and non-connected proteins were removed. Edges represent STRING confidence scores using all interaction sources available in the database.

The MAPK signature was derived from genes that were altered upon sotorasib treatment, combined with previously generated in-house data and canonical MAPK pathway genes reported in the literature. To calculate the signature value, we computed the mean log₂ fold change of each gene by comparing sotorasib- and DMSO-treated conditions within the respective genotype. Differences in gene-level responses within the predefined MAPK target gene signature were assessed using a two-sided paired Wilcoxon signed-rank test, in which matched log2 fold changes of individual signature genes between the indicated conditions were compared.

### Whole-exome sequencing and analysis

Genomic DNA was isolated from cell pellets with the Quick-DNA Miniprep Kit (Zymo). Library preparation and sequencing were performed by Macrogen, Inc. Mouse samples were processed with the Sureselect Mouse kit and human samples with the TWIST 2.0. All samples were sequenced on the Novaseq X platform with PE 150 bp at 100X coverage. Whole-exome sequencing data were processed using the nf-core/sarek pipeline (v3.5.1) with Nextflow (v25.04.6). Reads were aligned to the reference genome using BWA-MEM2 (v2.2.1) and processed with Samtools (v1.21) for format conversion, sorting, and indexing. Small variant calling was performed with FreeBayes (v1.3.6), Strelka (v2.9.10), and Mutect2 from GATK4 (v4.5.0.0), while structural variants were identified using Manta (v1.6.0) and copy-number alterations with CNVkit (v0.9.10). Where possible, tumor–normal paired analyses were used, and all calls were compared to the reference genome. A custom panel of normals, constructed from all available normal samples, was applied to further refine somatic variant calling. Variant annotation was performed using Ensembl VEP (v113.0). Resistant clones were compared to their parental cell lines.

### Protein extraction and immunoblotting

Cells were harvested and lysed with NP-40 buffer (150mM NaCl, 1%NP-40, 50mM Tris-HCL pH 8.0, cOmplete protease inhibitor cocktail (Roche), Pierce phosphatase inhibitor (Thermo Fisher). Lysates were sonicated, and cellular debris was removed via centrifugation. Protein concentration was measured with Pierce BCA kit (Thermo Fisher). 20 μg of protein per sample was boiled with DTT and 4X NuPAGE LDS sample buffer (Thermo Fisher) for 5 min at 95 deg before loading on a NuPAGE gel (Thermo Fisher). Proteins were blotted on a PVDF (0.45 µm, Merck) membrane subsequently. After blocking, the membranes were incubated with the primary antibody in 5% BSA/TBS-T overnight. After washing with TBS-T, the blots were incubated with the horseradish-peroxidase (HRP)-linked secondary antibody (1:2000 in 5% BSA/TBS-T) for a few hours. Finally, samples were incubated with Pierce ECL or ECL Plus substrate (Thermo Fisher) before imaging on a ChemiDoc Touch imaging system (Bio-Rad). Antibodies are listed in Supplementary Table 7.

### Recombinant protein expression

The His-RAPGEF1 (full-length) protein was recombinantly expressed in E. coli BL21(DE3) cells transformed with the respective plasmid and selected on LB-agar containing kanamycin. A single colony was expanded in LB medium with glucose, followed by large-scale expression in TB medium induced with 0.2 mM IPTG at 15 °C for 20 h. Harvested cells were lysed by high-pressure homogenization, and clarified lysate was subjected to immobilized metal affinity chromatography (IMAC) using a HisTrap HP column, with successive washes including ATP and Triton buffers to reduce contaminants. Eluted protein fractions were pooled, incubated with 3C protease for tag removal, and dialyzed overnight. The cleaved protein was further purified by reverse IMAC to remove tagged species, followed by size-exclusion chromatography (SEC) on a Superose 6 column. Highest purity pool was aliquoted, flash-frozen in liquid nitrogen, and stored at -70 °C.

### Nucleotide exchange assay

The following reagents were used: GDP (guanosine 5′-diphosphate, sodium salt; Sigma-Aldrich) 200 μM c(final), SOS1 catalytic domain (residues 564–1049, tagless; 29 mg/ml, EP19_55637) 0.25-1 μM c(final), RAPGEF1 (full-length, His-tagged, 0.3 mg/ml, produced at VBCF) 0.25-1 μM c(final), KRAS^G12C^ pre-loaded with MANT-GDP (1.26 mg/ml, EP14_1639) 2 μM c(final), MgCl₂ (1 M; Invitrogen, #AM9530G) 1mM c(final), HEPES buffer (1 M, pH 7.3; Thermo Scientific, #J16924-AE) 20mM c(final), and DTT (500 mM; Thermo Fisher, No-Weigh™ format) 1 mM c(final). All reagents were prepared in nuclease-free water where applicable. Exchange reactions were conducted in black 384-well plates (Cornig, Cat. No. 3820). Fluorescence was measured using an EnVision 2100 MultiLabel Reader (PerkinElmer), with readings taken every 10 seconds for 15 minutes (90 time points total). The exchange of MANT-GDP from KRAS^G12C^ was monitored by a decrease in fluorescence over time, indicating the displacement of the fluorescent nucleotide.

### Proteomics

For whole proteomics, cell pellets of wildtype or Rapgef-KO KP3C cells (n=3) were lysed in 10 M urea/50 mM HCl, sonicated, and protein concentrations were determined by Bradford assay. Proteins were reduced with DTT, alkylated with iodoacetamide, and sequentially digested with Lys-C and trypsin after dilution of the urea concentration. Peptides were desalted using Sep-Pak C18 cartridges (Waters), quantified by LC–UV against a Pierce HeLa digest standard, and labeled with TMTpro reagents (Thermo Fisher Scientific) according to the manufacturer’s instructions. Labeling efficiency and sample mixing were verified by LC–MS/MS. The pooled sample was desalted, fractionated by high-pH reversed-phase HPLC into 20 pooled fractions, and analyzed by nanoLC–MS/MS on an Orbitrap Eclipse mass spectrometer equipped with a FAIMS Pro interface (Thermo Fisher Scientific) operated in data-dependent acquisition mode. Raw data were processed in Proteome Discoverer v3.1 using the MSAmanda search engine against the UniProt mouse reference proteome supplemented with common contaminants. Carbamidomethylation of cysteine and TMTpro labeling of peptide N termini and lysines were specified as fixed modifications; methionine oxidation, N/Q deamidation, protein N-terminal acetylation, pyroglutamate formation, and carbamylation were included as variable modifications. Peptide-spectrum matches and proteins were filtered to a 1% false discovery rate using Percolator. Reporter ion intensities were used for protein quantification with sum normalization. Differential protein abundance was assessed using the limma package, retaining proteins identified by ≥2 peptide-spectrum matches and ≥3 quantified peptide groups.

### Alphafold interaction screen

AlphaFold-Multimer predictions were performed as described previously^78,79^. In brief, a “bait” and a “candidates” file was generated with the sequences of human KRAS and GEF proteins, respectively. Human protein sequences with matches to the Ras GEF superfamily domain were retrieved from the InterPro protein family database^80^. If the bait:candidate amino acid sequence was longer than 2500 residues, both sequences were split into smaller tiles with overlaps according to domain architecture.

### Protein sequence alignment

Uniprot sequences (RAPGEF1: Q13905, SOS1: Q07889, SOS2: Q07890) of proteins were loaded into JalView. Mafft tool was used to perform multiple protein alignment.

## Data availability

All data supporting the findings of this study are presented in the main figures, extended data figures and supplementary tables. Primary datasets generated in this study, including CRISPR screening data, dual-sgRNA library composition and sgRNA sequences, Quant-seq gene expression data, co-immunoprecipitation mass spectrometry proteomics data and whole-exome sequencing data will be deposited in public repositories, and accession numbers will be provided upon peer-reviewed publication. Until then, these data are available from the corresponding author upon reasonable request.

## Code availability

Custom code for screen analysis is available on GitHub: https://github.com/ZuberLab/dual-crispr-process-nf (Dual-sgRNA CRISPR screen NGS analysis pipeline) and https://github.com/ZuberLab/crispr-mageck-nf (CRISPR screen statistical analysis with mageck).

